# Macrophage targeting in meningioma: tumor-associated immune niche determines differential sensitivity to CSF1R blockade

**DOI:** 10.64898/2026.12.02.770722

**Authors:** Catharina Lotsch, Rolf Warta, Junguo Cao, Giulia Villa, Lena Jassowicz, Valentina Fermi, Gerhard Jungwirth, Philip Dao Trong, Yimin Pan, Amélie Wöllner, Niels Grabe, Amir Abdollahi, Andreas von Deimling, Sandro M. Krieg, Andreas Unterberg, Felix Sahm, Dieter Henrik Heiland, Christel Herold-Mende

## Abstract

**Background:** Meningiomas (MGMs) are the most common tumors of the central nervous system with a significant proportion exhibiting early and multiple recurrences that require novel systemic therapies. As MGMs are highly infiltrated by immunosuppressive tumor-associated macrophages (TAMs), these cells present attractive targets for immunotherapeutic approaches.

**Methods:** This study evaluated CSF1R blockade on TAMs of 48 MGM patients and whether TAM-reprogramming could enhance anti-tumoral T-cell activity. Treatment effects were analyzed at phenotypic, transcriptional and functional levels, including patient-derived 2D and 3D models. Patient tumors were characterized by clinical parameters and DNA panel-sequencing as well as single-cell RNA-sequencing (n=18/48) to decipher the tumoral immune niche, which was complemented by spatial transcriptomics in an independent MGM cohort (n=42).

**Results:** We observed high heterogeneity of treatment responses *ex vivo*, stratifying patients into responder, intermediate, and non-responder subgroups. While no anti-CSF1R sensitivity was observed in non-responders, TAMs from responder patients showed significant macrophage repolarization that further induced potent T-cell activation in 2D co-culture assays and 3D organoid models. Single-cell and additional spatial transcriptomics revealed distinct immune profiles among treatment subgroups that are accompanied by specific transcriptional and spatial ecosystems. Importantly, non-responders showed more immunosuppressive TAM populations, while tumors of responders demonstrated higher abundance of effector T-cells, dendritic-cells, and stress-associated macrophages. Moreover, our data suggest the TAM/T-cell ratio as a potential biomarker associated with anti-CSF1R sensitivity.

**Conclusions:** Altogether, this study highlights the impact of the tumor-associated immune niche for CSF1R blockade sensitivity and offers first evidence on the therapeutic potential of TAM targeting in human MGMs.

**Key points:** • CSF1R blockade of MGM-derived TAMs induces differential treatment response

• TAMs of responders show substantial reprogramming with enhanced anti-tumoral T-cell activity

• Anti-CSF1R sensitivity is associated with the tumoral immune niche and TAM/T-cell ratio

**Importance of the study:** Meningiomas (MGMs) present the most common primary brain tumor in adults. A substantial subset of clinically aggressive tumors shows poor patient prognosis, demanding novel systemic therapeutic options. This study provides new translational insight into the therapeutic potential of macrophage targeted CSF1R inhibition (CSF1Ri) in human MGMs. By treating tumor-associated macrophages (TAMs) from 48 patients *ex vivo*, we observed differential sensitivity to CSF1Ri that is highly associated with the tumor-specific immune niche. Responders demonstrated profound anti-tumoral TAM repolarization and enhanced T-cell activation, in contrast to no anti-CSF1R sensitivity in non-responders. Integrating single-cell and spatial transcriptomics revealed specific transcriptional and spatial immune ecosystems predictive of therapeutic response: responders were characterized by T-cell-dominant environments while non-responders showed highly immunosuppressive TAM-enriched niches. These findings uncover macrophage-driven mechanisms shaping anti-tumor immunity and offer a framework for stratifying patients who may benefit from CSF1R blockade in future immune-based clinical trials.

## INTRODUCTION

Meningiomas (MGMs) are the most common primary brain tumor in adults with a substantial subset of clinically aggressive cases showing poor patient prognosis.^1^ Treatment options are limited to surgery and radiotherapy.^2,3^ Given the success of immunotherapy in other cancers, it has attracted great interest for MGMs, especially T-cell-based therapies. However, clinical trials on immune checkpoint blockade (ICB) therapy, targeting the PD-1/PD-L1 axis, have not yet led to therapeutic breakthroughs.^4^ This is not surprising, as MGMs present in general a low tumor mutational burden, low numbers of tumor-infiltrating T lymphocytes (TILs), and a heterogeneous expression of immune checkpoint molecules.^5,6^ Moreover, MGMs are characterized by an immunosuppressive tumor microenvironment (TME) with high numbers of anti-inflammatory myeloid-cell populations, including tumor-associated macrophages (TAMs), whose presence has been associated with increased malignancy and promotion of tumor cell growth.^7–11^

Given their pro-tumoral nature, TAMs represent an attractive target for immunotherapeutic interventions.^12,13^ Among them, the strategy of TAM-reprogramming aims at exploiting macrophage plasticity to restore their anti-tumor properties.^13^ One of the best studied targets is the colony-stimulating factor-1 receptor (CSF1R), which is critical for macrophage survival and differentiation and, furthermore, appears to be a key player in promoting and maintaining their tumor-supportive functions.^12,14^ The therapeutic potential of CSF1R inhibition (CSF1Ri) has been investigated in several preclinical glioma models, yielding promising results.^15–17^ However, regarding MGMs, preclinical investigations are largely missing, especially studies using patient-oriented models to fully represent interpatient heterogeneity. Further, the underlying functional mechanisms of macrophage treatment and their effects on T-cell immunity remain to be elucidated.

Here, we investigated TAM-reprogramming using three CSF1R-targeting small molecule inhibitors (SMIs) in patient-derived MGM-TAMs in a large cohort of 48 tumor specimens. We performed a comprehensive analysis of macrophage repolarization towards a pro-inflammatory – formerly referred to as M1-like – state at multiple levels and assessed their influence on T-cell activation both in autologous co-culture and 3D organoid models. Additionally, we conducted an in-depth characterization of patient tumors including clinical data, mutational profile, single-cell RNA-sequencing (scRNA-seq), complemented by spatial transcriptomics to decipher distinct immune ecosystems in MGM. We observed differential therapeutic sensitivity to CSF1Ri leading to the stratification of patients into responder, intermediate and non-responder subgroups, with responder patients showing profound TAM repolarization and T-cell activation. Single-cell transcriptomics revealed substantial differences in the immune niche of responders, which was corroborated by independent spatial analyses. Altogether, our data provide a strong rationale on the efficacy of macrophage-targeting CSF1Ri in a defined subgroup of human MGMs, and further highlight patient-specific treatment responses associated with profound differences in the tumor-associated immune niche. This can guide biomarker identification and the pre-treatment selection of responsive patients.

## MATERIALS AND METHODS

### Patient specimens

MGM specimens and blood samples were obtained from patients undergoing surgery at the Department of Neurosurgery at the University Hospital Heidelberg (Germany) with the approval of the Heidelberg Ethics Committee (005/2003). Patients had given their written informed consent before surgery. For survival analysis, patients had been followed up for at least 36 months. Clinical characteristics are summarized in Table S1.

### Cell isolation and culture

Freshly resected tumor tissue was minced with scissors and dissociated in Tumor Dissociation Kit (TDK) enzymatic solution at 37°C for 1h using the GentleMACS Octo Dissociator following the manufacturer’s instructions (Miltenyi). CD11b+ cells were isolated by magnetic bead sorting as described before,^17^ and cultured in serum-free BIT medium (TableS2), diluted 1:1 with serum-free MGM-conditioned medium (MCM) derived from previously cultured MGM tumor cells (NCH93).^18^ Primary tumor cell cultures were cultivated from CD11b-negative fractions in HM2%-medium (TableS2) and authenticated by short tandem repeat DNA profiling analyses. Peripheral blood mononuclear cells (PBMCs) were isolated as described before.^19^

### TAM treatment

CSF1R inhibitors BLZ945, GW2580, PLX3397 (MedChemExpress) were reconstituted in DMSO at 10µM. Isolated CD11b+ cells were seeded at a density of 1Mio cells/mL. Culture purity was controlled as described (Fig.S1).^17^ After 24h-36h of cultivation, cells were treated with 1µM of SMIs in BIT medium (without MCM) or with DMSO (0.1%) as negative control. After 48h of treatment, TAM-conditioned medium (TAM-CM) was collected, centrifuged at 4,500xg for 10min at 4°C, and stored at -80°C until further use. SMI-treated macrophages were harvested by sequential incubation for 15min in DPBS (Sigma-Aldrich)/0.5% EDTA (Genaxxon bioscience) and for 2min in Trypsin 0.25%/EDTA solution (ThermoFisherScientific) at 37°C. Cells were then processed by multicolor flow cytometry (FC) staining or pelleted for RNA isolation.

### T-cell phenotype assay

Peripheral T-cells were isolated from PBMCs by negative selection using the Dynabeads Untouched human T-cells Kit (Invitrogen) according to the manufacturer’s instructions. T-cells were rested overnight in T-cell medium with 600U/ml IL-2 (StemCell Technologies). The next day, T-cells from two patients were seeded in fresh T-cell medium and mixed with an equal volume of another patient’s TAM-CM from each treatment condition in a non-autologous setting. After 48h incubation, T-cells were analyzed by multicolor FC.

### Multicolor FC analysis

All steps were performed at 4°C. Cells were washed 2x with FC buffer (TableS2) and stained with the LIVE/DEAD Fixable Violet Dead Cell Stain Kit (Invitrogen) according to the manufacturer’s instructions. After washing, cells were incubated in Fc-blocking reagent solution (TableS2) for 15min. Cells were stained with respective antibody solutions or controls for 30min in the dark. After washing, cells were either fixed with 2% PFA (Merck Millipore) solution for extracellular staining (T-cells) or fixed and permeabilized using the eBioscience Foxp3/Transcription Factor Staining Buffer Set (Invitrogen) following the manufacturer’s protocol for intracellular staining (TAMs). Cells were stored at 4°C until analysis using an LSR-II flow cytometer and the FACSDiva software (BD Biosciences). Details of antibodies are summarized in Table S3.

### CSF1R treatment response score

FC data on patient-derived SMI-treated TAMs and TAM-CM-incubated T-cells were applied in a treatment score stratifying patients into responders, intermediate and non-responders (Fig. 1e). Therefore, four selected FC parameters were evaluated compared to the respective DMSO control to assess CSF1Ri effects on TAMs (level 1) and T-cells (level 2). M1-like reprogramming was assessed by (1) a decreased expression of M2-like CD163 on CD68+ TAMs and (2) an increased expression of M1-like HLA-DR on CD68+ TAMs. Activation of CD3+ T-cells was assessed by an increased expression of the early T-cell activation marker CD69 on (3) CD8+ T-cells and (4) CD4+ T-cells. Since all three SMIs share the same target, treatment response was considered positive if at least two of three SMIs elicited the desired treatment response compared to the DMSO control, yielding a value of +1 for each parameter. Finally, counts of all four parameters were added up, resulting in a treatment score of 3-4 for responders (green), 2 for intermediate patients (yellow), 0-1 for non-responders (blue).

**Fig. 1:**
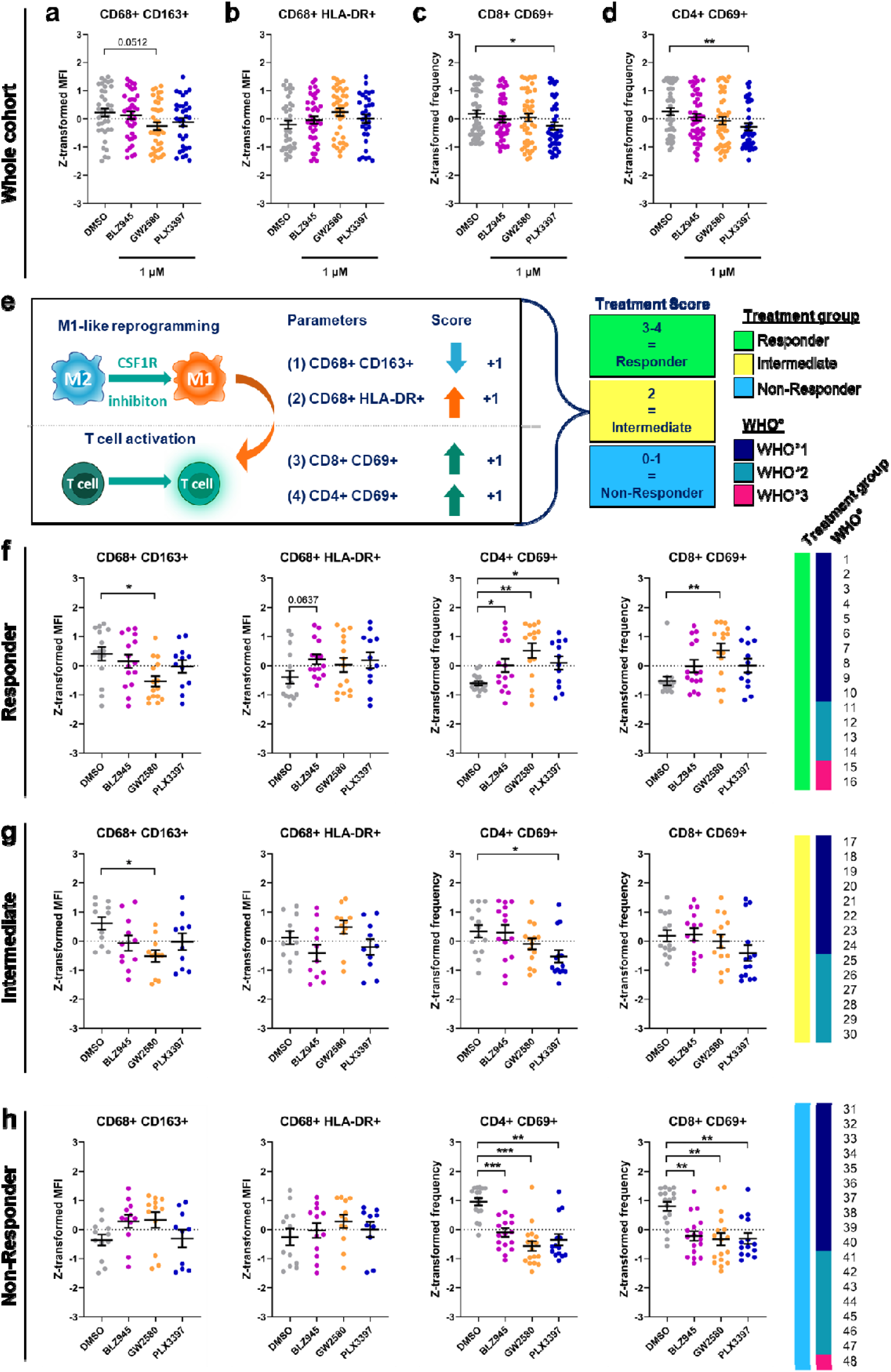
CSF1R-targeting results in differential treatment response for MGM-TAMs and peripheral T-cells independent of WHO grading. (a-b) Protein expression levels for **(a)** M2-like marker CD163 and for **(b)** M1-like marker HLA-DR were determined in the whole cohort by flow cytometry analysis measured as median fluorescence intensity (MFI). **(c-d)** T-cell protein expression levels for CD69 of **(c)** CD8+ subsets and **(d)** CD4+ subsets were determined for the whole cohort and measured as positive frequencies gated on CD3+ CD4+ T-cells and CD3+ CD8+ T-cells, respectively. The figures show Z-transformed data with the mean and SEM. **(e)** Schematic illustration of experimental treatment response score to stratify patients into responder, intermediate and non-responder subgroups by assessing both M1-like reprogramming and T-cell activation induced by CSF1R inhibition of MGM-TAMs. For a positive treatment response (increased M1-like state and T-cell activation) a value of +1 was given for each parameter, adding up to a total score of 3-4 for responder, 2 for intermediate and 0-1 for non-responder patients. **(f-h)** Flow cytometry data according to stratified treatment subgroups showing MFIs for CD163 and HLA-DR for CD68+ MGM-TAMs and frequencies of CD69-expressing CD8+ and CD4+ peripheral T-cells for **(f)** responder (n=16), **(g) i**ntermediate (n=14) and **(h)** non-responder (n=18) patients. The figures show Z-transformed data with the mean and SEM. *, *P*<0.05; **, *P*<0.01; ***, *P*<0.001.

### Immune cell killing assay

Killing assays were performed as described earlier using patient-derived MGM specimens in a fully autologous setting except the following:^17^ TAM-CM from each treatment condition was added to the wells in an equal volume in triplicates, and 5µl of Precision Count Beads (BioLegend) were added per well to enable the determination of absolute cell counts per sample.

### Formation, cultivation and treatment of tumor organoids

MGM organoids were generated by bioprinting cells from freshly prepared or frozen MGM single-cell suspensions into 96-well ultra-low attachment microplates at 50,000 cells per well in BIT medium (TableS2) containing 10% FCS. Live/dead staining was performed with the Live/Dead Staining Cell Imaging Kit (Life Technologies) following the manufacturer’s protocol. After reaggregation, MGM organoids were treated *in vitro* with the CSF1R inhibitor GW2580 on day 4 in culture (1µM, 5µM and 10µM), while DMSO served as a negative control (max. 0.25%). Treatment was performed for 72h and was analyzed by CellTiter-Glo 3D cell viability assay (Promega) according to the manufacturer’s instructions. Generated bioluminescence was measured using an Infinite 200 photometer (Tecan).

### Griess diazotization reaction-based assay

Nitrite levels were quantified in TAM-CM samples using a Griess diazotization reaction-based assay as described.^17^

### Cytometric bead array

To determine levels of selected cytokines and chemokines in TAM-CM specimens, LEGENDplex Human Essential Immune Response Panel (13-plex) Kit (V-bottom) was used according to the manufacturer’s instructions (BioLegend) and measured on an LSR-II flow cytometer set-up following the LEGENDplex manual setup procedure. Acquired data were processed using the LEGENDplex software (BioLegend).

### Estradiol analysis

ß-estradiol (E2) levels in blood-derived serum specimens of female patients were assessed at the Central Laboratory of the University Hospital Heidelberg (Analysis Center).

### Statistical analysis

For final analysis, experimental data were either standardized by Z-transformation for each patient to account for interpatient heterogeneity (*Z* = (*x*−*µ*)/*σ* with Z=transformed value, x=value, µ=mean value, σ=standard deviation) or standardized to controls of the respective patient. Standardized data were statistically analyzed using the GraphPad Prism software using Wilcoxon matched-pairs signed rank test or two-tailed paired Student’s t-test, while Mann-Whitney tests were applied to non-normally distributed data. A p-value of <0.05 was considered statistically significant with the following nomenclature: *, *P*<0.05; **, *P*<0.01; ***, *P*<0.001; ****, *P*<0.0001.

### RNA-sequencing analysis

RNA-sequencing analysis of SMI-treated TAMs was performed as described.^17^ Further details are summarized in Supplementary Materials.

### Control treatment of MGM tumor cell lines and CD11b+ cells

Dose-response curves for CSF1R inhibitors were investigated in three MGM tumor cell lines as described,^20^ and additionally in CD11b+ macrophages. Further details are summarized in Supplementary Materials.

### Multicolor immunofluorescence stainings

Immunofluorescence stainings of tumor tissue samples and organoids were performed as described,^10,17,21^ and analyzed with QuPath (https://qupath.github.io/). Antibody details are summarized in Table S5. Further details are summarized in Supplementary Materials.

### DNA panel-sequencing analysis

Tumor specimens were analyzed as described^20^ using the NPHD2022A panel.^22^ Further details are summarized in Supplementary Materials.

### scRNA-seq analysis

For scRNA-seq, CD45+ immune cells were isolated by fluorescence-activated cell sorting (FACS) from frozen MGM single-cell suspensions and processed following the Chromium Next GEM Single Cell 3’ Reagent Kit v3.1 (Dual Index) protocol according to the manufacturer’s instructions (10x Genomics). Upon cell loading, cells derived from three patients were multiplexed as described (scSNPdemux).^23^ Single-cell data analysis was performed using Seurat objects in R (https://www.r-project.org/) and Python (https://www.python.org/) and performed as described.^24^ After quality control (QC), Illumina Infinium OncoArray single nucleotide variant (SNV) data derived from patients’ blood DNA were processed to identify genotypes for individual cells in the single-cell dataset, resulting in the identification of the host origin of each single cell.^23^ In brief, batch-corrected horizontal data integration, clustering, and cell type annotation were performed and final labels were encoded at two hierarchical levels (Cell type level 1 and 2). Co-expression networks within the myeloid compartment of scRNA-seq data were inferred using high-dimensional weighted co-correlation network analysis (WGCNA) as described.^24^ Functional annotation, weighted module scoring and spatial projection were performed as described.^24^ Further details are summarized in Supplementary Materials.

### Spatial transcriptomics analysis in MGM tissue

Spatial transcriptomics were performed according to the Visium CytAssist protocol as described,^24^ using formalin-fixed, paraffin-embedded (FFPE) tissue blocks from n=7 MGM. Cell type deconvolution and spatial data analysis was performed as described.^24^ For the spatial TAM/TIL ratio, tumor-associated myeloid (TAM) signal was defined as the sum of macrophage, dendritic and microglia-like modules (including proliferative and antigen-presenting states), and tumor-infiltrating T lymphocyte (TIL) signal as the sum of CD4 and CD8 modules. For each sample, TAM/TIL ratios were computed from mean spot-level scores and displayed as ordered point–line plots, with ratio=1 as reference. Further details are summarized in Supplementary Materials.

## RESULTS

### CSF1Ri results in differential treatment responses

CSF1Ri was investigated on tumor samples of n=48 MGM patients including a substantial amount of clinically aggressive tumors (TableS1). Treatment-induced changes of TAM cellular phenotypes were assessed regarding M2-like CD163 and M1-like HLA-DR, and for the early T-cell activation marker CD69 for CD8+ and CD4+ T-cell subsets (Fig. 1a-d, Fig.S2a). Surprisingly, this revealed an almost significantly reduced expression of CD163 only in GW2580-treated MGM-TAMs (*P*=0.0512; Fig. 1a) and no T-cell activation for all SMIs when analyzing the entire cohort (Fig. 1c-d). However, treatment-induced expression changes were found very heterogeneous for individual patients. Therefore, FC data of TAMs and T-cells were used to build a CSF1Ri treatment score (Fig. 1e), stratifying patients almost equally into responder (n=16), intermediate (n=14) and non-responder (n=18) subgroups independent of WHO grading (Fig. 1d-f). Noteworthy, TAMs from responders showed a clear M1-like polarization with reduced expression of CD163 and PD-L1 upon GW2580 treatment (*P*<0.05; Fig. 1f; *P*=0.058; Fig.S2d) and an increased expression of HLA-DR upon BLZ945 treatment (*P*=0.064, Fig. 1f). Moreover, only for responders, CSF1Ri of MGM-TAMs resulted in profound T-cell activation with significantly increased frequencies of CD69-expressing cytotoxic T-cells for GW2580 (*P*<0.01) and helper T-cells for all three SMIs (*P*<0.05; *P*<0.01; Fig.1f). Within the intermediate subgroup, we only found significantly reduced expression levels of CD163 (GW2580: *P*<0.01; Fig. 1g), and PD-L1 (*P*=0.067 for GW2580; *P*<0.05 for PLX3397; Fig.S2e) but no further T-cell activation (Fig. 1g, Fig.S2h). Whereas, for non-responders, we observed no M1-like repolarization (Fig.1h, Fig.S2f) and even an opposing effect for T-cell activation with significantly reduced frequencies of CD69-expressing T-cells (*P*<0.01; *P*<0.001; Fig.1h) and reduced CD38 expression in CD8+ T-cells (Fig.S2i). Interestingly, although all four parameters were rated equally, substantial differences among the three treatment subgroups were mainly determined by the effects of CSF1Ri of MGM-TAMs on T-cells.

### Clinical and molecular analyses indicate potential associations of CSF1R response with radiotherapy, patient age and sex

Analysis of clinical parameters and DNA panel-sequencing of tumors revealed no significant associations with anti-CSF1R sensitivity (Fig. 2, TableS1). However, highest frequency of clinically aggressive tumors (n=11/18; 61.1%) and pathogenic mutations in the tumor-suppressor gene *NF2* (n=9/18; 50%) were observed in the non-responder subgroup.^2,25^ Additionally, four of five patients, who had received pre-operative radiotherapy, were classified as responders even though all of these patients were treated for a recurrent tumor, suggesting that irradiation might impact CSF1Ri sensitivity of TAMs.

**Fig. 2:**
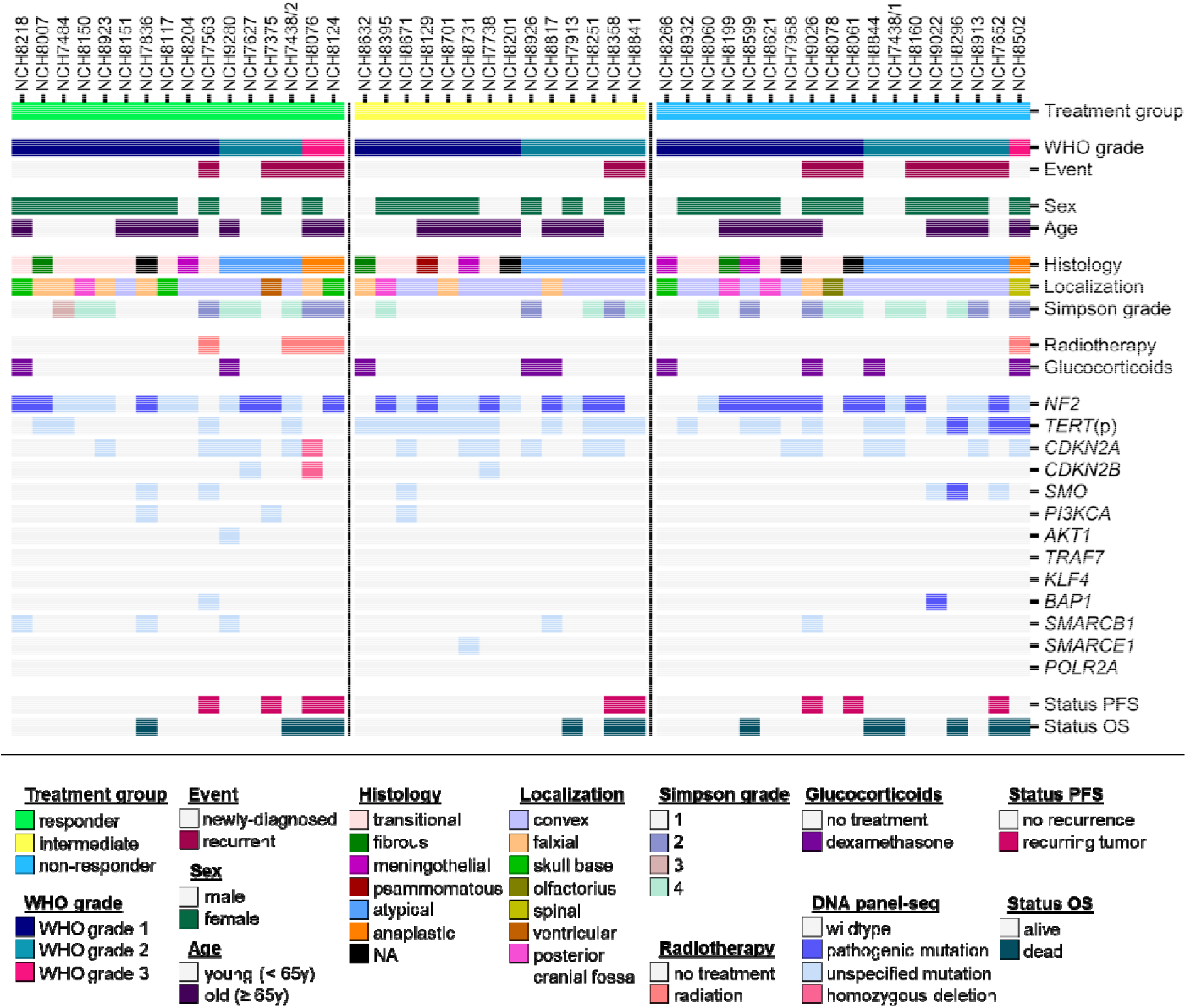
Meningioma patient cohort according to CSF1R-targeting treatment subgroups including clinical and molecular data. Heatmap shows experimental, clinical and molecular data of MGM patient cohort (n=48) including treatment subgroup, WHO grade, tumor event, sex, age, histology, anatomic localization, Simpson grade, pre-surgical radiotherapy, pre-surgical glucocorticoids, results of the DNA panel-sequencing analysis with the MGM-relevant genes *NF2, TERT(*p*), CDKN2A, CDKN2B, SMO, PI3KCA, AKT1, TRAF7, KLF4, BAP1, SMARCB1, SMARCE1, POLR2A*, status progression-free survival (PFS) as well as status overall survival (OS) during time of follow-up (<36 months). NA, not available.

We further observed a trend towards younger women (≤50y) among responders, and the opposite for male patients (Fig.S3a-c). We analyzed E2 levels in serum of female patients to investigate potential associations between hormone levels, presumed time of menopause (51-60y) and CSF1R response (Fig.S3d-f).^26^ Interestingly, only patients with high E2 levels (>40pg/mL) belonged to the responder and intermediate subgroups (Fig.S3e).^27^ However, there were no significant differences between treatment subgroups, likely due to the large number of non-detectable samples (<12pg/mL, Fig.S3f). Nevertheless, these observations suggest that biological sex, age, female hormone levels and pre-operative radiotherapy might influence the activation state and immune responsiveness, and thus particularly therapeutic effects of TAM-targeting CSF1Ri.

### CSF1R response is associated with distinct myeloid and lymphoid cell subsets in the TME

To investigate whether treatment response patterns correspond to specific features of the tumor immune niche, scRNA-seq analyses were performed on FACS-isolated CD45+ immune cells of responder (n=8), intermediate (n=3), and non-responder (n=7) patients using the 10xGenomics Chromium. After stringent QC, 64,969 cells (73.5%) were confidently assigned to individual patients and subjected to batch-corrected horizontal data integration, clustering, and cell type annotation (Fig. 3a, Fig.S4a). In total, 32 transcriptionally distinct cell populations were identified based on cluster-specific gene expression profiles, including 14 myeloid-cell clusters, comprising 10 macrophage subsets (*NLRP3, IL1B*) and 2 dendritic-cell (DC; *FLT3*) clusters, alongside 12 T-cell (*CD3D, CD3E, CD3G*), 3 B-cell (*CD79A, CD79B*), and 3 natural-killer (NK)-cell (*NKG7, KLRF1*) clusters (Fig. 3b-c, TableS4-S5).

**Fig. 3:**
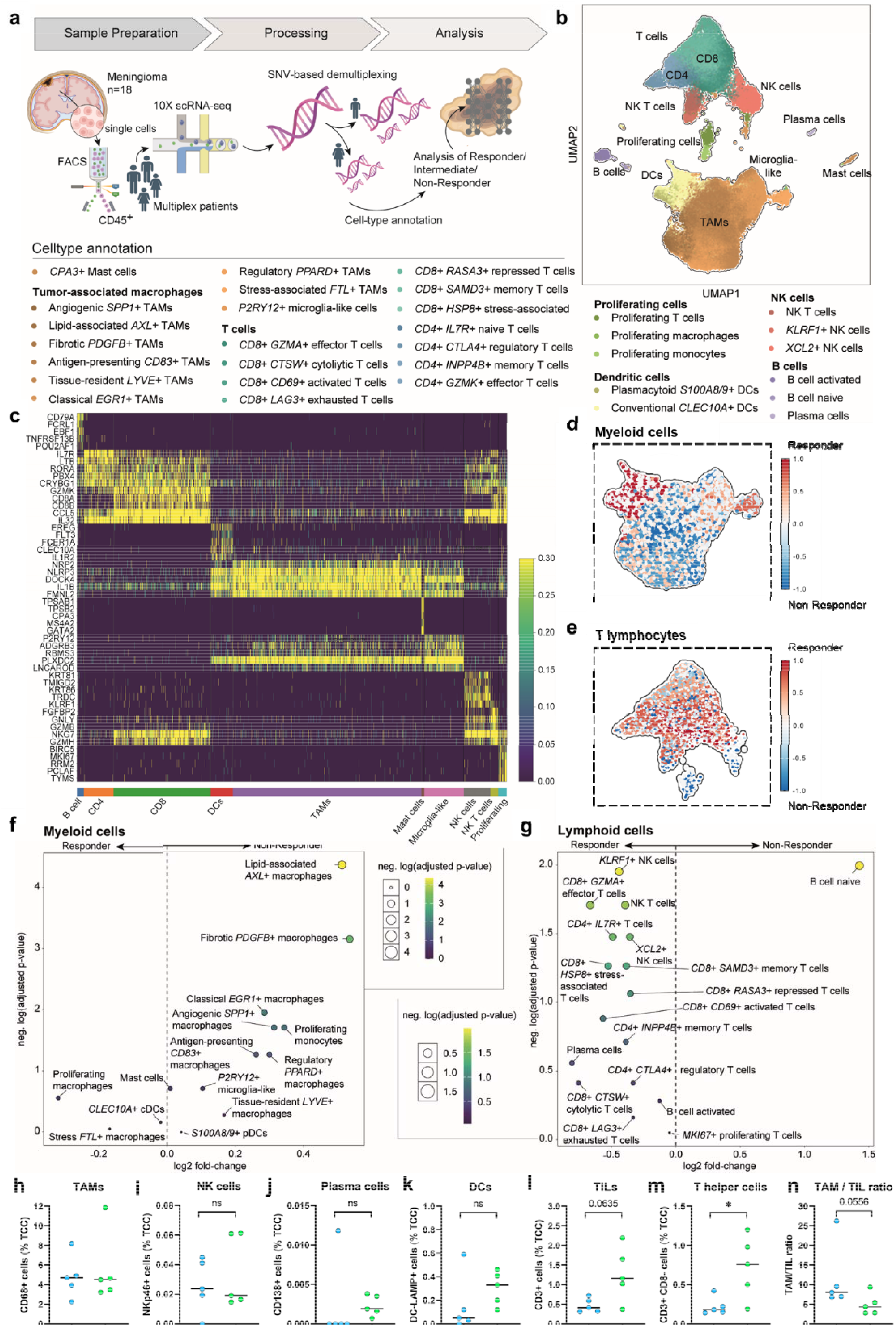
Single-cell RNA-sequencing analysis of meningioma-derived immune cells. **(a)** Illustration of the single-cell RNA-sequencing (scRNA-seq) workflow. CD45+ immune cells were isolated by FACS from MGM-derived single cell suspensions (n=18) and processed by the 10x Genomics scRNA-seq protocol in a multiplex approach (n=3 per run). After high-throughput sequencing of cDNA libraries, data were analyzed including SNV-based demultiplexing, horizontal data integration, cell clustering and cell-type annotation. **(b)** UMAP representation of 64,969 single cells colored by major immune cell classes including myeloid-cells (TAMs, dendritic-cells (DCs), microglia-like cells, mast cells), lymphoid cells (CD4+ T-cells, CD8+ T-cells, NKT-cells, NK-cells, B-cells, plasma-cells) and proliferating immune cells. **(c)** Heatmap showing scaled expression of marker genes used for annotation of cell clusters. **(d-e)** UMAP representation with color indicating the cellular response phenotypes computed on specific cell type enrichment within the treatment subgroups (1 for responder, 0 for intermediate, -1 for non-responder) with zoom on **(d)** myeloid-cells and **(e)** T lymphocytes. **(f-g)** Volcano plots showing the differential enrichment of **(f)** myeloid-cell and **(g)** lymphoid cell subclasses in responder vs. non-responder patients. **(h-k)** Validation of bioinformatic scRNA-seq findings by tissue cytometry in MGM tissue of n=5 non-responder vs. n=5 responder patients for specific immune cell populations showing infiltration for **(h)** TAMs (CD68+ cells/total cell count (TCC), **(i)** NK-cells (NKp46+ cells/TCC), **(j)** plasma-cells (CD138+ cells), **(k)** DCs (DC-LAMP+ cells/TCC) and **(l)** TILs (CD3+ cells/TCC), **(m)** T helper cells (CD3+CD8- cells/TCC), **(n)** TAM/TIL ratio (%CD68+ cells/ %CD3+ cells [of TCC]). Level of significance: *, *P*<0.05.

Cell type enrichment across all treatment subgroups revealed that enrichment of myeloid cells was associated with lower anti-CSF1R sensitivity, whereas increased lymphoid cell populations correlated with improved response outcomes (Fig. 3d-g, Fig.S4b). As stratification was based on TAM-reprogramming through CSF1Ri (Fig. 1e), cell type enrichment within the myeloid compartment was analyzed in more detail (Fig.3d+f). Altogether, conventional *CLEC10A+* DCs (cDCs; *CLEC10A, FLT3*), proliferating (*TOP2A*) and stress-associated *FTL+* macrophages (*FTL, C1QA, C1QB*), characterized by oxidative stress gene expression signatures, were enriched in the responder subgroup. In turn, fibrotic *PDGFB+* macrophages (*PDGFB, OLR1*), and a small subset of lipid-associated *AXL+* macrophages (*AXL, LPCAT2, APOE,*) demonstrated notable accumulation in the non-responder subgroup (p_adj_<0.001). Lymphoid cells (Fig.3e+g) were significantly enriched in the responder subgroup including *CD8+GZMA+* effector T-cells (*GZMA, CD96*) and several NK-cell subsets, such as NKT-cells (*NKG7, CD3D*), *KLRF1+* and *XCL2+* NK-cells, and *CD4+IL7R+* naïve T-cells (p_adj_<0.05). Further, naïve B-cells were significantly enriched in the non-responder subgroup (p_adj_<0.01), while presence of *CD38+* plasma-cells and *MS4A1*+ activated B-cells was associated with responders.

To evaluate our scRNA-seq findings on the enrichment of specific immune cell subsets in the different treatment subgroups, tissue cytometry was performed on whole-tissue slides of patient tumors,^10,21^ analyzing n=5 responder vs. n=5 non-responder cases (Fig.3h-m). We observed no substantial differences for the infiltration of TAMs and NK-cells (Fig.3h-i), whereas plasma-cells, DCs, CD3+ TILs and particularly CD4+ TILs tended to be increased in responders (Fig.3j-m). Moreover, the TAM/TIL ratio (CD68+/CD3+ cells per total cell count (TCC)) revealed an almost two-fold higher ratio in non-responders (8.02 vs. 4.39 in responders) and just failed to reach the level of significance (*P*=0.056, Fig.3n), suggesting a relatively higher TAM infiltration among immune cells in non-responders, which might contribute to a more immunosuppressive TME in these tumors and thus a reduced responsiveness to CSF1Ri.

### Treatment-related secretome and transcriptome changes corroborate successful TAM-reprogramming in responsive patients

To investigate functional changes, we analyzed the secretome and transcriptome of MGM-TAMs across treatment subgroups (Fig. 4a-i). First, nitrite levels, serving as a surrogate for enzymatic activity of the M1-like enzyme iNOS and its corresponding NO-production,^28,29^ were determined in TAM-CM (n=42). Nitrite concentrations were significantly increased only in responders upon GW2580 (*P*<0.05) and PLX3397 treatment (*P*<0.01; Fig.4a) but not for intermediate and non-responder cases (Fig. 4b-c). Secondly, cytokine levels in TAM supernatants (n=47) revealed notable variations of the anti-inflammatory cytokine TGF-β1 upon SMI treatment.^30^ In responders, a highly significant decrease of TGF-β1 was observed upon GW2580 treatment (*P*<0.01; Fig. 4d), but not in intermediate or non-responder patients (Fig.4e-f). This might present a relevant SMI-induced change in the secretome of MGM-TAMs further affecting T-cell activation states.^31^

**Fig. 4:**
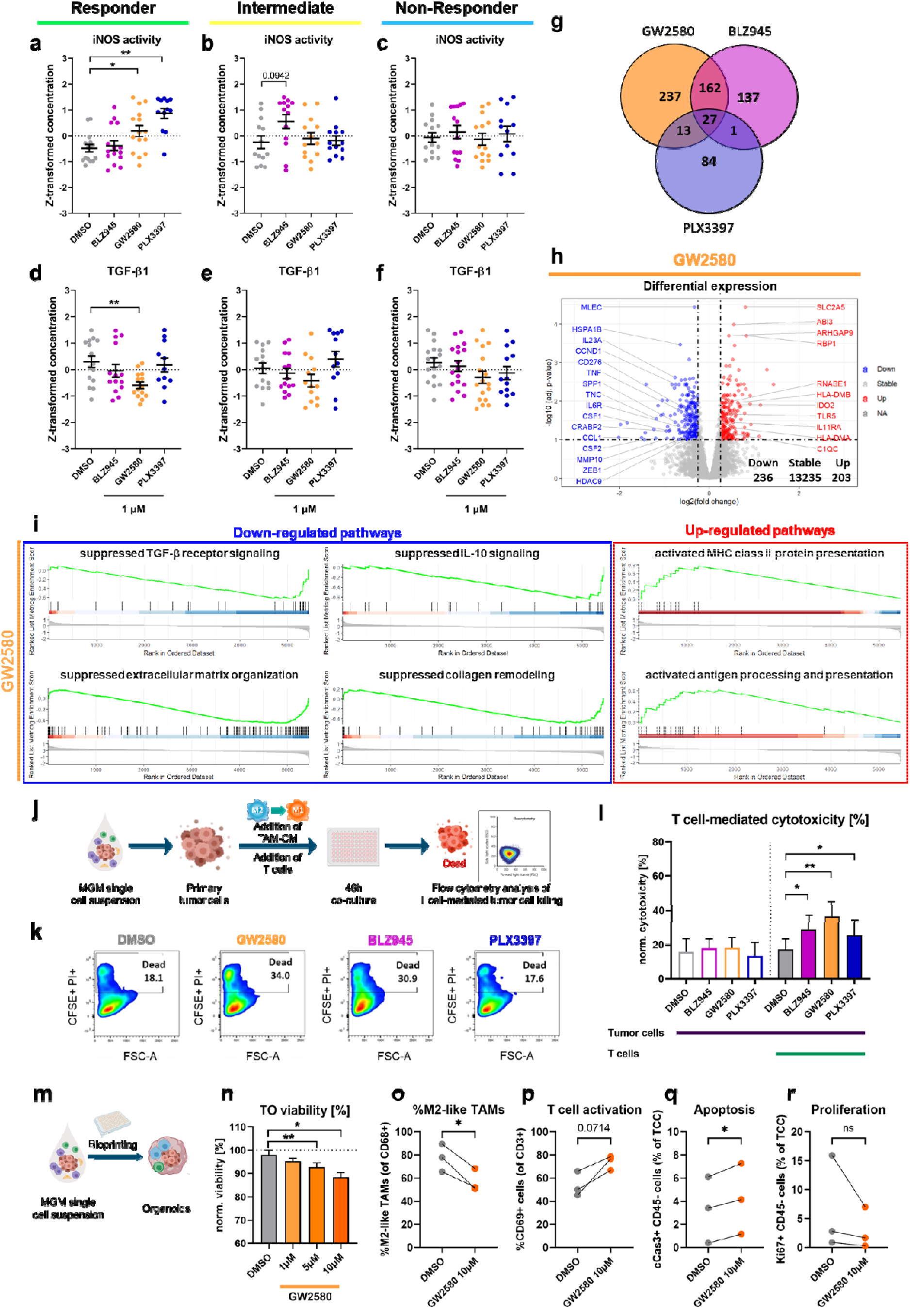
CSF1R blockade induces M1-like functional changes in MGM-TAMs and further improves T-cell-mediated cytotoxicity and potential anti-tumoral activity in MGM organoids in responsive patients Analysis of TAM-conditioned medium (TAM-CM) after CSF1R inhibitor treatment for **(a-c)** M1-like iNOS activation and **(d-f)** M2-like TGF-β1 cytokine levels according to treatment subgroups for **(a+d)** responder (n=16), **(b+e)** intermediate (n=14) and **(c+f)** non-responder (n=18) patients. Figures (a-f) show Z-transformed data with the mean and SEM. **(g)** Venn diagram showing the overlap of differentially expressed genes in SMI-treated MGM-TAMs (n=6) analyzed by RNA-sequencing. **(h)** Volcano plots of differentially expressed genes comparing GW2580-treated and DMSO-treated MGM-TAMs (blue, downregulated genes; red, upregulated genes; p_adj_<0.1, log_2_(FC)>0.5). **(i)** Gene set enrichment analyses showing significantly down-regulated (blue) M2-like and significantly activated (red) M1-like pathways upon treatment of MGM-TAMs with GW2580 (p_adj_<0.1, log_2_(FC)>0.5). **(j)** Workflow for T-cell-mediated tumor cell killing assay. Primary MGM cells and peripheral T-cells were incubated with supernatants of SMI-treated TAMs in an autologous setting and tumor cell death was assessed by flow cytometry. **(k)** Flow cytometry plots illustrating percentages of dead tumor cells for control (DMSO) and SMI-treated MGM-TAM conditions. **(l)** Cytotoxicity in the absence or presence of autologous T-cells and upon addition of TAM-CM normalized to the control condition (tumor cells alone; n=7). **(m)** MGM organoids were generated by bioprinting a defined cell number of patient-derived tumor single cell suspensions into 96-well cell-repellent microplates. **(n)** Viability analysis of GW2580-treated MGM organoids normalized to the control condition (untreated organoids; n=5). **(o-r)** GW2580 treatment-induced changes in MGM organoids (n=3) showing **(o)** proportions of M2-like TAMs (% CD163+ and/or CD204+ cells of CD68+ cells), **(p)** T-cell activation (% CD69+ cells of CD3+ cells), **(q)** tumor cell apoptosis (% of cCas3+CD45- cells of total cell count (TCC)) and **(r)** tumor cell proliferation (% of Ki67+CD45- cells of TCC) stained by multicolor immunofluorescence and analyzed using QuPath. Level of significance: *, *P*<0.05; **, *P*<0.01.

Additional RNA-sequencing analyses in MGM-TAMs of responsive patients (n=6) revealed 661 differentially expressed genes (p_adj_<0.1, log_2_(FC)>0.5) with the largest overlap found between BLZ945- and GW2580-treated samples (Fig.4g). Notably, GW2580 treatment induced the strongest changes in the transcriptional profile of MGM-TAMs including 236 down-regulated and 206 up-regulated genes, of which several genes were associated with TAM-reprogramming (Fig.4h, TableS6).^32,33^ Among them, immunosuppressive M2-like marker genes were down-regulated, including *IL6R, SPP1*, *CD276* and *CSF1*. Among up-regulated genes, we found typical M1-like marker genes, including *RNASE1*, *HLA-DMA* and *HLA-DMB*. BLZ945 treatment induced weaker but similar changes in the transcriptional profile of MGM-TAMs (Fig.S5a), whereas PLX3397 treatment effects were smallest (Fig.S5b). In addition, gene set enrichment analyses (GSEA) demonstrated several up- and down-regulated pathways upon GW2580 treatment (p_adj_<0.1, log_2_(FC)>0.5; Fig. 4i, TableS6). Among them, lower transcript levels of pro-tumoral pathways were observed, including suppressed IL-10 and TGF-β receptor signaling, suppressed collagen remodeling and extracellular matrix (ECM) organization. In turn, higher transcript levels related to a pro-inflammatory state were found, such as antigen processing and MHC class II antigen presentation.^31,34^ In addition, lower transcript levels were observed for the ERK1/2 and MAPK cascades (downstream targets of CSF1R; TableS7),^14^ thus indicating successful CSF1Ri by GW2580. Altogether, gene expression analyses revealed substantial changes in the transcriptional profile of MGM-TAMs, corroborating successful anti-tumoral polarization in responsive patients.

### GW2580 treatment improves T-cell-mediated cytotoxicity and shows anti-tumoral activity in MGM organoids

The influence of CSF1Ri of MGM-TAMs on the functional state of T-cells and their ability to spontaneously kill autologous tumor cells was investigated in co-culture assays in an autologous setting (n=7; Fig.4j-k). T-cell-mediated cytotoxicity was significantly increased for all three SMIs (*P*<0.05; *P*<0.01; Fig.4l). Notably, GW2580 induced the strongest effect with a two-fold increase in cytotoxicity, indicating a strong functional T-cell activation most likely mediated by TAM-reprogramming.

To study CSF1Ri in a more natural TME, we used a MGM organoid model, where tumor organoids (TOs) were prepared by bioprinting MGM single-cell suspensions, leading to formation of viable TOs over several days in culture (Fig.4m, Fig.S5c-h). Maintenance of tissue-like architecture was demonstrated by the presence of tumor cells (EMA+), ECM (Fibronectin+), and immune cells (CD3+ TILs, CD68+ TAMs; Fig.S5f-g). CSF1Ri of MGM-TOs by GW2580 (n=5) resulted in significantly reduced viability at 5μM and 10μM, respectively (*P*<0.01; *P*<0.05; Fig.4n). Direct cytotoxic effects of SMIs on TAMs or tumor cells due to higher drug concentrations were excluded by treating three MGM tumor cell lines and MGM-derived CD11b+ cells (n=3; Fig.S6a-b). Importantly, no cytotoxic effects on cell viability of tumor cells and MGM-TAMs for GW2580 were observed, whereas reduced cell viabilities were monitored for the other two SMIs at 10μM in MGM tumor cells. Accordingly, reduced TO viability upon GW2580 treatment seems to be a direct effect of successful TAM-reprogramming on the immune niche and tumor cells. Tissue cytometry analyses (n=3) revealed a significant reduction in proportions of M2-like polarized TAMs (CD163+ and/or CD204+ of CD68+ TAMs; *P*<0.05; Fig. 5o, Fig.S7a) and a trend for increased T-cell activation (CD69+ of CD3+ T-cells; *P*=0.0714; Fig.5p, Fig.S7b) in GW2580-treated TOs at 10µM, corroborating our previous observations in 2D co-culture assays for responsive patients (Fig.1f, Fig.4l). Moreover, treatment with 10µM GW2580 led to increased tumor cell apoptosis and decreased tumor cell proliferation, as shown by increased numbers of cleaved caspase-3+ (cCas3+) CD45- cells (*P*<0.05; Fig.4q, Fig.S7c) and decreased Ki67+CD45- cell numbers (Fig.4r, Fig.S7c). Altogether, our patient-oriented functional 2D and 3D (co-)culture assays demonstrated that GW2580 treatment significantly enhanced not only T-cell-mediated cytotoxicity but also further induced substantial anti-tumoral effects in our patient-derived MGM-TO model in CSF1Ri-responsive patients.

**Fig. 5:**
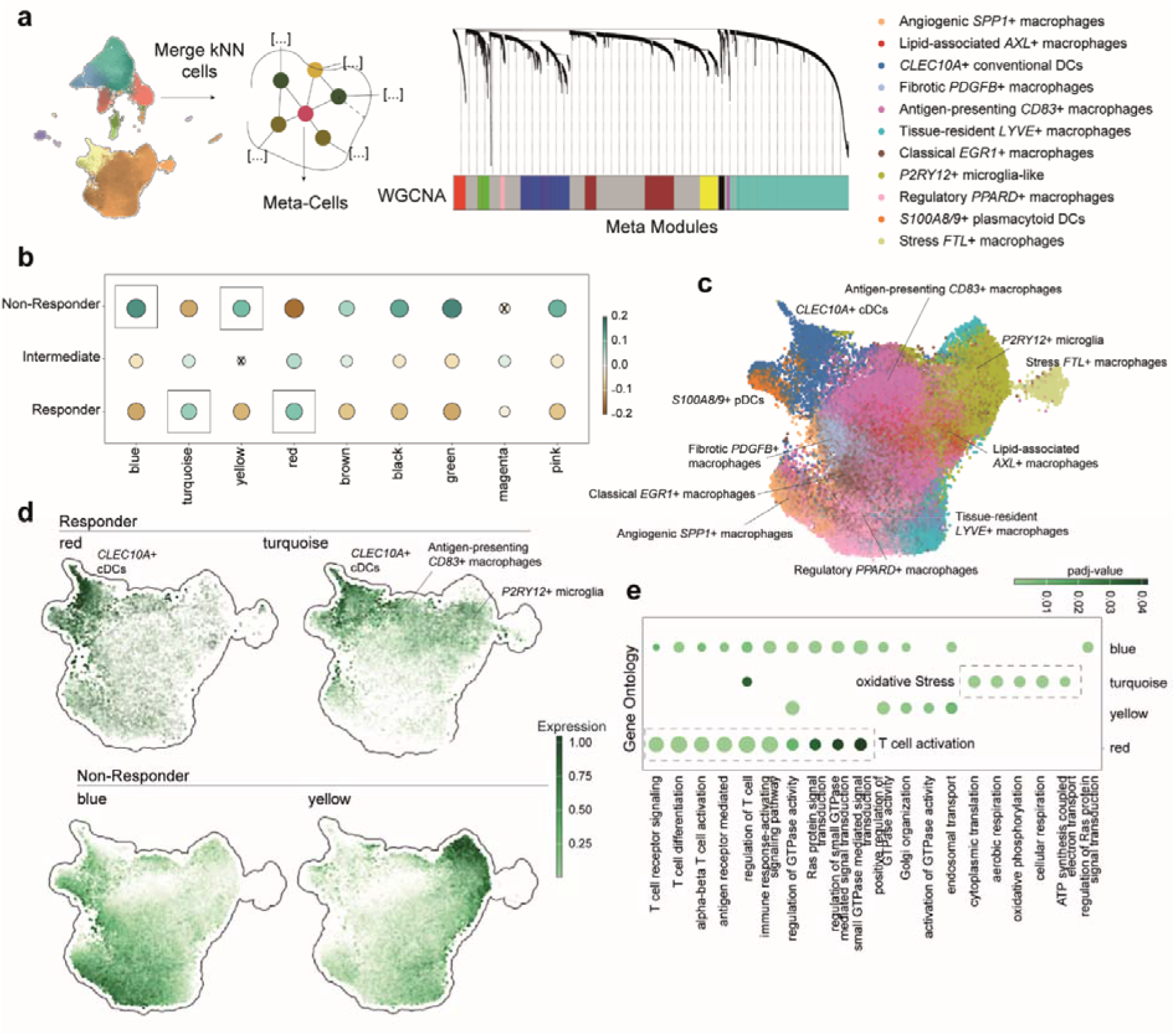
Single-cell RNA-sequencing analyses identify transcriptional modules associated with CSF1R responsiveness. **(a)** Bioinformatic workflow for the weighted co-correlation network analysis (WGCNA) using meta-cell generation, gene co-expression module detection, and module assignment. **(b)** Dot plot showing the distribution of WGCNA modules across responder, intermediate, and non-responder patient groups. The red and turquoise modules were significantly associated with responders (p<0.01), while modules marked with X contain non-significant associations **(c)** UMAP representation of myeloid-cells colored by cell type annotation. **(d)** Projection of red and turquoise module eigengenes onto UMAPs reveals enrichment of red in conventional *CLEC10A+* dendritic-cells (cDCs) and turquoise in antigen-presenting *CD83+* macrophages and *P2RY12+* microglia cells for responder as well as of blue and yellow module eigengenes for non-responder. **(e)** Gene ontology enrichment analysis for red and turquoise modules showing pathway-level functional differences (p<0.001).

### Single-cell and spatial transcriptomics identify distinct immune niches associated with CSF1R therapeutic sensitivity

To further investigate the immune ecosystem organization that may influence sensitivity to CSF1Ri, we performed high-dimensional WGCNA (hdWGCNA) on k-nearest neighbor (kNN)-derived meta-cells constructed from the single-cell transcriptomic data solely focusing on the myeloid cell compartment (Fig. 5a). This approach revealed nine distinct gene co-expression modules, among which the red and turquoise modules showed the strongest association with treatment response, while the yellow and blue modules were highly associated with non-responders (*P*<0.01, Fig. 5b). Cell type annotation and projection of module *eigengene* scores onto the UMAP revealed that the red module was primarily enriched in *CLEC10A+* cDCs, while the turquoise module was also enriched in *CLEC10A+* cDCs and in *P2RY12+* microglia-like populations (Fig.5c-d). In turn, the blue and yellow modules were more broadly distributed but primarily enriched in immunosuppressive TAM populations, such as angiogenic *SPP1+* macrophages, regulatory *PPARD*+ TAMs, and tissue-resident *LYVE+* macrophages (Fig.5c-d). GSEA demonstrated that the red module was significantly enriched for T-cell-related biological pathways, including T-cell differentiation and receptor signaling (*P*<0.001), suggesting a pro-inflammatory and immunostimulatory transcriptional program (Fig.5e). In contrast, the turquoise module was enriched for metabolic gene sets related to aerobic respiration, oxidative phosphorylation, and mitochondrial function (all *P*<0.001).

To investigate the spatial distribution and contextual relevance of these transcriptional programs, we performed spatial transcriptomic profiling of n=7 individual MGM specimens and validated key findings in an independent cohort of n=35 tumors using cell2location-based deconvolution. Spatial enrichment maps (n=7) for responder-associated (red, turquoise) and non-responder-associated (yellow, blue) modules were first generated, showing spatial co-localization of respective aggregates (Fig. 6a). Spatial correlation analysis of WGCNA module scores and cell type abundance revealed the presence of four dominant immune ecosystems, defined by differential enrichment of T-cells, macrophages, DCs, and B-cell lineages (Fig. 6b). Notably, the red module showed spatial co-localization with regions enriched for several activated lymphoid populations, suggesting a role in shaping a permissive environment for T-cell infiltration. Next, we examined gene expression of the non-responder- (yellow, blue) and responder-associated (red, turquoise) aggregates to estimate the proportion of CSF1R responders in the entire spatial cohort (n=42; Fig. 6c-d). Interestingly, we observed three major subgroups, resembling the division into responder, intermediate and non-responder patients from the original MGM cohort (n=48), of which a substantial number were recognized as responders (n=16) with higher expression of red and turquoise modules. In turn, non-responders presented the smallest subset (n=10) and showed higher expression of yellow and blue modules, while intermediate cases (n=14) were identified by ambiguous expression of all four modules. Finally, we assessed the TAM/TIL ratio per sample to investigate whether increased WGCNA module scores associated with CSF1R therapeutic sensitivity are related to distinct immune cell infiltration patterns (Fig. 6d). We observed a clear trend towards a higher TAM/TIL ratio with decreasing CSF1R responsiveness and vice versa, which is consistent with our previous findings (Fig.3n). Altogether, these data support a model in which distinct transcriptional and spatial ecosystems, shaped by specific immune cell landscapes, particularly those enriched in antigen-presenting DCs and pre-activated lymphocytes balancing immunosuppressive TAM populations, provide a favorable context for CSF1R-directed therapeutic reprogramming.

**Fig. 6:**
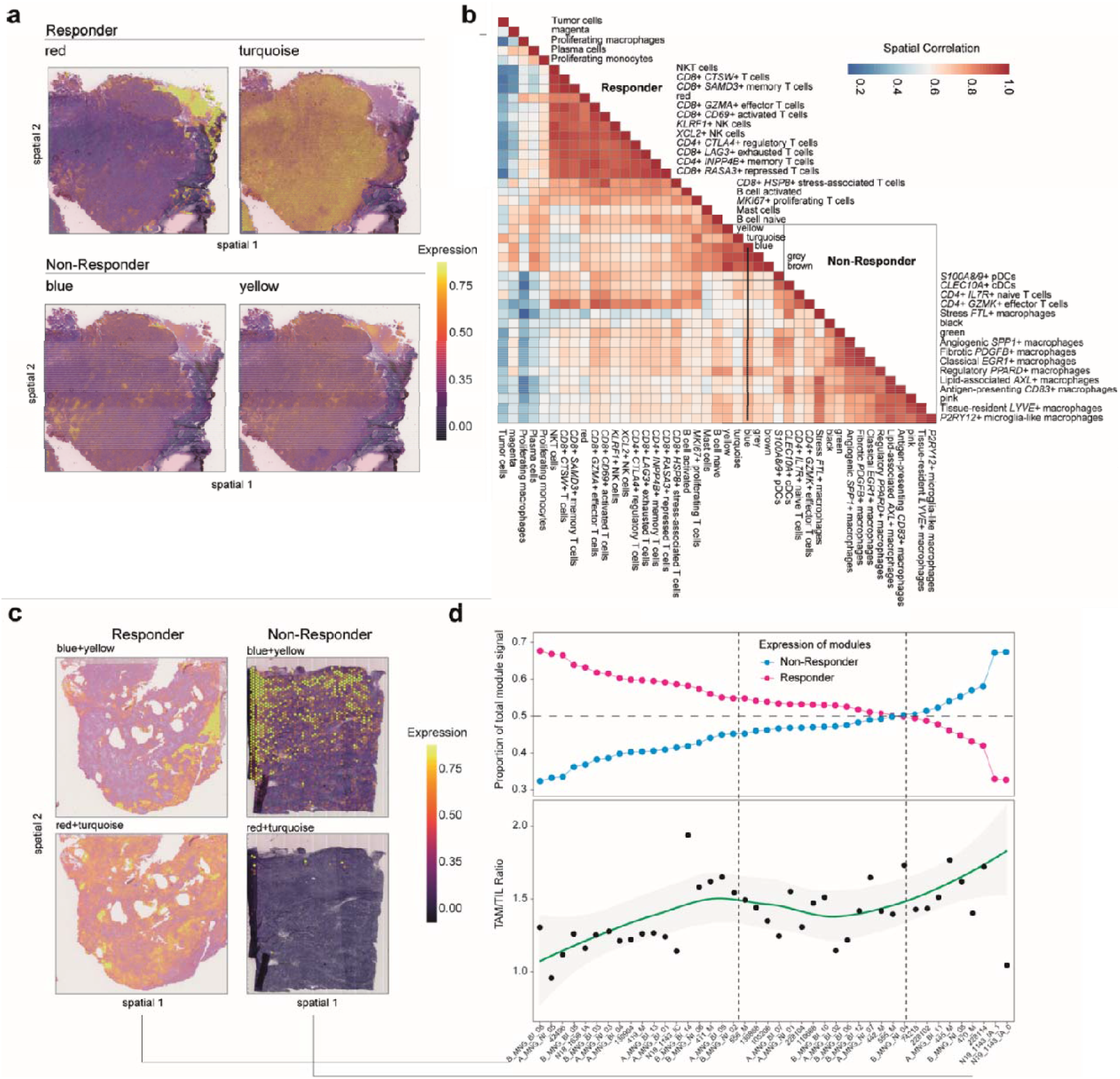
Spatial transcriptome analyses identify immune ecosystems related to CSF1R therapeutic sensitivity in meningioma tissue specimens. **(a)** Spatial data map showing module expression across tissue regions, highlighting distinct regional enrichment of red/turquoise modules (responder) and yellow/blue modules (non-responder). **(b)** Spatial correlation analysis of weighted co-correlation network analysis (WGCNA) module scores and cell type abundance derived from cell2location revealing distinct immune niches for responder and non-responder. **(c)** Exemplary spatial transcriptomics specimens showing higher expression for responder (red/turquoise) or non-responder aggregates (yellow/blue). **(d)** Spatial data showing expression of responder and non-responder modules across the entire cohort (upper graph) and computed TAM/TIL ratio per sample (lower graph).

## DISCUSSION

Achieving durable clinical responses with immunotherapeutic approaches remains a major challenge in the field of immuno-oncology, while the prediction of patient-specific treatment responses is still very demanding.^35^ Particularly in so-called immunologically-cold tumors, which are characterized by low T-cell infiltrates but high numbers of immunosuppressive myeloid cells, ICB therapies largely failed to prove their clinical efficacy. Consequently, research on macrophage targeting has experienced a great surge of interest and led to the development of several therapeutic strategies. Among these, CSF1Ri is one of the best-studied approaches, but surprisingly, the associated compounds have clinically remained far below initial expectations.^12–14^

To address this inconsistency, we examined the therapeutic implications of CSF1Ri in MGM, i.e., in an immunologically cold tumor.^5^ Treatment effects of three CSF1R inhibitors on MGM-TAMs and their impacts on the adaptive immunity were investigated in a large cohort of 48 patients, analyzing changes in protein expression, transcriptional programs, cytokine release, and phenotypic and functional activation of patient-derived T-cells, stratifying patients into responder, intermediate and non-responder subgroups. In responders, TAMs displayed profound anti-tumoral polarization while inducing phenotypic and functional activation of T-cells in patient-oriented 2D and 3D models, whereas in non-responders CSF1Ri largely failed to induce desired immunological activation. Subsequent characterization of parental tumors, including clinical data, genetic alterations, scRNA-seq of tumor-derived immune cells, and tissue cytometry analyses, identified distinct tumor-associated immune niches among treatment subgroups. Notably, responders showed profound enrichment of effector T-cells, DC subsets and oxidative stress-associated macrophages, while non-responders showed strong accumulation of immunosuppressive macrophages, such as fibrotic and lipid-associated TAMs. These findings suggest that tumors of responders may represent a more immunologically active TME, whereas tumors of non-responders may have a highly immunosuppressive niche. Furthermore, spatial transcriptomics analyses in an independent MGM cohort confirmed the presence of distinct immune ecosystems characterized by specific transcriptional profiles for T-cell activation and oxidative stress, favoring anti-CSF1R therapeutic sensitivity.

It is well-known that the TME can significantly determine the therapeutic success in each individual cancer patient.^36,37^ For T-cell-based ICB therapies, three major patient subgroups are described, including (1) responders showing direct and durable responses, (2) partial responders with innate response but acquired resistance, and (3) non-responders showing innate resistance.^38^ Treatment subgroups in our study most likely reflect this categorization. However, investigations on the differential sensitivity to CSF1Ri are rare and have so far only been performed using mouse models of two other cancer types.^39,40^ In contrast, this study examined a large number of patient-derived specimens that more accurately reflect interpatient tumor heterogeneity. Altogether, our findings suggest that differential sensitivity to CSF1Ri may be highly related to patient-specific immune niches. This is further supported by previous pre-clinical studies on glioblastoma (GBM)^40^ and colon cancer,^39^ suggesting that this observation may apply to other immunologically-cold tumors as well and thus may present a general phenomenon. Therefore, we explicitly emphasize the need to stratify cancer patients for TAM-targeting treatment strategies based on the patients’ individual immune niche, and not to limit these principles to T-cell-based therapies. This may be especially important for brain malignancies, which are characterized by a highly immunosuppressive TME with low T-cell numbers but high TAM infiltration, including MGMs, low-grade gliomas and GBMs.^6,41^ Interestingly, we recently proposed TAM and TIL infiltration as MGM-specific biomarkers, and identified tumors with high TAM/low TIL infiltration as the clinically most unfavorable category, showing poor progression-free survival (PFS) in patients.^10^ Based on this, the subset of non-responder patients would actually fall into this unfavorable high TAM/low TIL group, while responders would belong to the high TAM/high TIL category, showing more favorable PFS. In line with this assumption, spatial MGM specimens with a higher TAM/TIL ratio were associated with low CSF1R responsiveness and vice versa. Consequently, TAM/TIL infiltration rates may not only be predictive for clinical outcome of MGM patients but also provide insight into the success of macrophage-targeting and T-cell-based interventions and could guide patient stratification in future clinical trials.

Furthermore, therapeutic sensitivity to CSF1Ri seems to be influenced by other extrinsic factors, such as patient age, gender, and by pre-operative radiotherapy. In our analyses, CSF1Ri tended to be more efficacious in younger women, presumably before the age of menopause.^26^ Notably, recent studies have observed sex-based differences in the immune system, and that especially sex hormones may shape both sex-specific immune niches and anti-cancer immune responses.^42^ Additionally, pre-operative radiotherapy was associated with improved response rates in patients with recurrent tumors, suggesting that irradiation combined with CSF1R-targeting may result in enhanced anti-tumoral immune responses in MGM.^43^ This idea is further supported by a study from Akkari and colleagues, in which CSF1Ri combined with radiotherapy significantly improved survival outcome in preclinical GBM models.^44^

So far, solely one study has investigated the therapeutic potential of CSF1Ri in MGM using anti-CSF1/CSF1R antibodies in mice.^11^ Importantly, in our study, we provide novel data on the use of CSF1R-targeting SMIs, which may be more advantageous for clinical use, and evaluated patient-derived MGM specimens representing interpatient tumor heterogeneity more accurately.^11,18^ Moreover, our comparative analysis identified GW2580 as the most promising compound for macrophage reprogramming, which is in line with a recent study on CSF1Ri using patient-derived GBM specimens.^17^ Additionally, GW2580 administration showed promising results in different mouse models of GBM, melanoma, lung, and prostate cancer and led to impaired tumor growth and reduced numbers of pro-tumoral macrophages.^45–47^ Although GW2580 has not yet been clinically studied for any tumor type, our data support further testing of this compound.

In summary, we provide strong evidence for the therapeutic efficacy of the TAM-targeting CSF1R inhibitor GW2580, resulting in substantial TAM reprogramming and anti-tumoral T-cell responses in a subset of patient-derived MGM specimens. Moreover, our comprehensive analyses demonstrated differential sensitivity to CSF1Ri *in vitro*, which most likely has been significantly influenced by the state and immunological composition of the TME in parental tumors. Therefore, these findings strongly emphasize the need for accurate stratification of patients for future immunotherapeutic interventions based on patient-specific immune niches, and to investigate the clinical use of GW2580 in “immuno-typed” MGM patients.

## List of Supplementary Materials

### Materials and Methods

Fig. S1: Purity control of tissue-derived CD11b+ macrophages in culture.

Fig. S2: CSF1R-targeting of patient-derived MGM-TAMs and their effect on peripheral T-cells.

Fig. S3: Age distribution among treatment subgroups in male and female patients and analysis of estradiol levels in serum of female patients.

Fig. S4: Single-cell RNA-sequencing analysis of MGM-derived immune cells.

Fig. S5: RNA-sequencing analysis in SMI-treated MGM-TAMs and patient-derived 3D *ex vivo* meningioma organoid model.

Fig. S6: Control experiments of CSF1R-targeting in MGM tumor cell lines and MGM-derived TAMs. Fig. S7: Analysis of GW2580 treatment in MGM organoids by multicolor immunofluorescence staining.

Table S1: Clinicopathological characteristics of meningioma patients. Table S2: List of media and buffers.

Table S3: List of primary antibodies.

Table S4: Marker genes for level 1 cell type annotation in single-cell RNA-sequencing analysis. Table S5: Marker genes for level 2 cell type annotation in single-cell RNA-sequencing analysis. Table S6: Differentially expressed genes of MGM-derived TAMs upon SMI treatment.

Table S7: Differentially expressed gene sets among GW2580 treated and DMSO treated MGM derived CD11b+ cells.

## Acknowledgments

We are grateful to Mandy Barthel, Ronja Trunk, Oskar Fürst, and Lars Bischoff for their excellent technical assistance. We thank the Omics IT Data Management Core Facility (ODCF), the Microarray, the Next-Generation-Sequencing, and the Single-cell Open Lab Core Facilities at the German Cancer Research Center (DKFZ, Heidelberg, Germany) as well as the Next-Generation-Sequencing Core Facility of the Medical Faculty Mannheim at Heidelberg University for providing excellent technical support. Figures 1e, S2a, S5c, S5d, and S5j were created with Biorender.com.

## Funding

German Cancer Aid grant #70112956 (RW, CHM)

DFG Heisenberg Program #HE 8145/5-1 and #HE 8145/5-2 (DHH) German Cancer Consortium (DHH)

BMBF (German Ministry of Education and Research) Transcan PLASTIC project (DHH)

## Author contributions

**Conceptualization:** CL, RW, DHH, CHM

**Methodology:** CL, RW, JC, GV, LJ, VF, GJ, FS, DHH, CHM

**Investigation:** CL, RW, JC, GV, PDT, YP, AW, NG, AA, AvD, SK, AU, FS, DHH, CHM

**Visualization:** CL, RW, DHH, CHM **Funding acquisition:** RW, DHH, CHM **Project administration:** RW, DHH, CHM **Supervision:** RW, DHH, CHM

**Writing – original draft:** CL, RW, DHH, CHM

**Writing – review & editing:** all authors.

## Data and materials availability

All data are being securely held within the Division of Experimental Neurosurgery, Department of Neurosurgery at the University Hospital of Heidelberg, Germany. All data have been systematically cataloged and are readily available. Bulk RNA-seq data from SMI-treated TAMs (GSEXXXXXX) and single-cell RNA-seq data (GSEXXXXXX) are available on the Gene Expression Omnibus (GEO) database.

