## Supplementary Materials, Figures & Tables for "Macrophage targeting in meningioma: tumor-associated immune niche determines differential sensitivity to CSF1R blockade"

#### Materials and Methods

##### RNA-sequencing analysis

Whole RNA was isolated from CD11b+ cell pellets using QIAGEN RNeasy Micro Kits according to the manufacturer’s instructions. RNA concentration and RNA integrity number (RIN) were determined using the Bioanalyzer 2100 (Agilent). For ultra-low RNA-sequencing, RNA samples were submitted to the Next-Generation Sequencing (NGS) Core Facility at the German Cancer Research Center (DKFZ), where cDNA libraries were prepared. Sequencing was performed on a NovaSeq 6000 system (Illumina), using S4 flow cells, and paired-end 100bp read type. For analysis, reads were mapped to the human reference genome GRCh38.p7 and quantified with STAR v. 2.6.0c.[48] Analysis and identification of differentially expressed genes was performed in R (4.4.1; https://www.r-project.org/) by DESeq2 (3.15) and clusterProfiler (4.12.2). For differential gene expression analysis, adjusted p-values ($p_{adj}$) were used. For final data analysis, level of significance was set to $p_{adj}<0.1$ with $Log_2(\text{Fold Change})>0.25(=Log_2(FC))$.

##### Treatment of MGM tumor cell lines and CD11b+ cells

Control assays were performed to investigate potential cytotoxic effects of CSF1R-targeting SMIs on MGM tumor cell lines and tissue-derived CD11b+ TAMs. To this end, Ben-Men1, IOMM-LEE, and NCH93 were used as MGM tumor cell lines[18] as well as CD11b+ macrophages derived from primary WHO°1 tumors. For the assay, cells were seeded at appropriate cell numbers in 96-well plates using DMEM complete medium for MGM tumor cell lines and BIT-medium (TableS2) for CD11b+ macrophages. The next day, cells were treated with SMIs in six concentrations (0.1nM, 1nM, 10nM, 0.1µM, 10µM, 10µM) to generate a dose-response curve while DMSO (max. 0.1%) served as negative control and Staurosporine (100nM) as positive control. Treatment effect was assessed by using the CellTiter-Glo 2.0 cell viability assay (Promega) according to the manufacturer’s instructions and an Infinite 200 photometer (Tecan) for bioluminescence measurement.

#### **Multicolor immunofluorescence stainings of tumor specimens and organoids (tissue cytometry)**

For multicolor immunofluorescence stainings of tumor tissue samples and organoids, cryosectioning was performed using a cryostat (Leica Microsystems), for which specimens were embedded in Tissue-Tek O.C.T. compound (Sakura). Slides (Marienfeld Superior) were prepared with two sections (5-7µm) each, dried overnight at RT and fixed with acetone (Carl Roth) for 10min at -20°C. For each tumor tissue specimen, one slide for subsequent HE-staining was prepared to ensure sufficient tumor cell content of >60% and low necrosis content of <20%, which was verified by an experienced neuropathologist (AvD). Primary antibodies specific for CD68, CD163, CD204/MSR1, DC-LAMP, CD3, NKp46, CD138, CD8, CD69, CD45, cCas3, Ki67, Fibronectin, and EMA/MUC1 were used (details see Table S5). For staining, primary antibodies were diluted in background-reducing antibody diluent (DAKO) and incubated for 1h at RT. For secondary antibody labeling, host-matching secondary antibodies (AF488, AF555, AF647; all Invitrogen) were diluted in a DPBS solution containing DAPI (ThermoFisherScientific) in a 1:1000 dilution for staining cell nuclei in the specimens. For Zenon labeling, primary mouse antibodies were diluted in DAKO solution and mixed with corresponding Zenon Mouse IgG Labeling Kits (Invitrogen) according to the manufacturer’s instructions, and incubated for 1h at RT. Object slides were washed in-between stainings in 1X PBS with 0.05% Tween 20 (Sigma Aldrich). For image acquisition, object slides were mounted with cover medium and slips, dried overnight at RT, and then digitized using the fluorescence microscope Olympus IX51 (fluorescent channels DAPI, AF488, AF555, AF647) with a 20X magnification and automated multiple image acquisition using the Olympus CellSense dimension software. Fluorescent signals in acquired multicolor images were background-corrected using negative control sections. Final image analyses were performed using standardized cell detection and object classification algorithms in QuPath (https://qupath.github.io/).

#### **DNA panel-sequencing analysis**

Targeted DNA panel-sequencing was performed on tumor-derived DNA to identify genetic aberrations typical for MGMs. For this purpose, DNA was extracted from freshly frozen high-quality tumor tissue specimens (>60% tumor cell content, <20% necrosis content; 50mg) using the QIAGEN Allprep DNA/RNA Mini Kit according to the manufacturer’s instructions and the QIAGEN TissueLyser LT. DNA concentration and purity were determined using the NanoDrop 2000 analyzer (ThermoFisherScientific). For panel-sequencing, DNA samples were submitted to the Neuropathology Department of the University Hospital Heidelberg and sequencing was performed using the NPHD2022A[22] panel on a NovaSeq 6000 system (Illumina) using SureSelect XT HS2 DNA reagent Kits (Agilent) according to the manufacturer’s instructions. Final analyses for annotation and interpretation of genetic variants identified by DNA panel-sequencing data were refined by checking identified mutations manually using website tools (including https://civicdb.org/, https://cancer.sanger.ac.uk/cosmic, https://www.cbioportal.org/, https://www.oncokb.org/).

#### DNA microarray analysis

Peripheral DNA samples were prepared from patient-derived whole blood specimens to perform subsequent DNA microarray analysis to identify single nucleotide variants (SNVs, or single nucleotide polymorphisms (SNP)) of individual patients. DNA was isolated from blood specimens using the MasterPure DNA Purification Kit for Blood (Biozym Scientific) following the manufacturer’s protocol. DNA concentration and purity were determined using the NanoDrop 2000 analyzer. For targeted genotyping array, blood DNA samples were submitted to the Microarray Core Facility (DKFZ) and processed using the Infinium OncoArray-500K v1.0 BeadChip Kit and the iScan system (Illumina) according to the manufacturer’s instructions.

#### scRNA-seq analysis

##### 10x Genomics scRNA-seq protocol

For scRNA-seq, frozen MGM single-cell suspensions were processed using the EasySep Dead Cell Removal Annexin V Kit (StemCell Technologies) and stained as described before using antibodies for CD45 and CD11b (Table S5) as well as PI for live/dead discrimination. After FC staining, cells were filtered and processed for fluorescence-activated cell sorting (FACS) using the FACSAria III instrument and FACSDiva software (BD Biosciences). FACS-isolated immune cells were chilled on ice and immediately processed using the Chromium Next GEM Single Cell 3’ Reagent Kit v3.1 (Dual

Index) protocol according to the manufacturer’s instructions (10x Genomics). Upon cell loading, cells derived from three patients were multiplexed, following the protocol by Wong and colleagues (scSNPdemux)[23], and pooled in one lane on the Chromium Next GEM Chip G (10x Genomics), which was overloaded with a total of 21,000 cells per run, corresponding to approximately 7,000 cells per patient. For performance of the scRNA-seq protocol, equipment, reagents and consumables were prepared according to the manufacturer’s instructions (10x Genomics). For sequencing, cDNA library samples were pooled and submitted to the (NGS Core Facility (University Hospital Mannheim). Sequencing was performed on a NovaSeq 6000 system, using an S2 flow cell, and paired-end read type (28bp and 90bp).

#### Single-cell preprocessing, normalization and embeddings

Raw unique molecular identifier (UMI) count matrices were imported into Seurat. Cells were filtered using dataset-level quality control (QC) metrics (library size, complexity, and mitochondrial/ribosomal proportions). Expression was normalized to 10,000 counts per cell and log1p-transformed. Variable features were selected with Seurat defaults, followed by scaling and principal component analysis (PCA). For downstream Python workflows, Seurat objects were converted to SingleCellExperiment and then to AnnData via reticulate while preserving sparsity. Gene identifiers were enforced to be unique (adata.var_names_make_unique). Mitochondrial and ribosomal gene flags were recreated in Python (adata.var[“mt”], adata.var[“ribo”]). QC metrics were recomputed using sc.pp.calculate_qc_metrics with percent_top=None. For SNV-based deconvolution, Illumina Infinium OncoArray SNV data were processed to identify genotypes for individual cells in the single-cell dataset, resulting in the identification of the host origin of each single cell.[23] Batch effect removal was performed using single-cell variational inference (scVI) model from the scVI-tools package with patients and sequencing batch as covariates. Latentspace was defined n=50 and the model was trained for 400 epochs. Gene expression reconstruction and latent-space embeddings were used for further clustering.

#### Graph construction, clustering and cell-type annotation

Shared nearest-neighbor graphs were constructed from the scVI representation; clusters were obtained with the Louvain community detection routine in Seurat, with resolution tuned to preserve immune and myeloid heterogeneity. Cluster identities were assigned via curated marker panels and harmonized against internal references. Closely related subclusters were collapsed into coherent compartments where appropriate, while obvious artefactual classes were removed. Specific relabeling rules were applied by selecting specific marker genes for cell subsets using Azimuth (https://azimuth.hubmapconsortium.org/) with reference datasets of PBMCs and GBmap.[49] Final cell type annotations in the MGM single-cell dataset were refined manually by integrating automated cell annotations from Azimuth with marker gene expression analysis of individual clusters using website tools (https://www.genecards.org/, https://www.proteinatlas.org/) and extensive literature research.[32,33] Final labels were encoded at two hierarchical levels (Cell_type_level_1 and Cell_type_level_2) and linked to a fixed, desaturated Set3-derived palette generated with spAnchor::getSubColors to ensure categorical color consistency across figures.

#### Differential cell-type abundance and compositional testing

Cell-type composition across treatment strata (Responder, Intermediate, Non-Responder) was summarized as contingency tables of Cell_type_level_2-condition and converted to per-sample proportions where patient identifiers were available. Global distributional differences were assessed by Chi-square tests on aggregated counts. For cell-type-specific differences between groups, two-sided Mann–Whitney U tests were performed on per-sample proportions to avoid pseudo-replication; P values were adjusted by Benjamini–Hochberg within each analysis block. Effect sizes are reported as absolute proportion differences and log2 fold changes of mean proportions.

#### Co-expression network inference

Co-expression networks within the myeloid compartment of single-cell RNA-sequencing data were inferred using high-dimensional weighted co-correlation network analysis (hdWGCNA). To stabilize co-expression, metacells were generated by 50-nearest-neighbor pooling in PCA space within (Cell_type_level_2 - patient) strata (k=50, max_shared=30, target_metacells≈500). A signed network was built; soft-thresholding power was selected by scale-free topology diagnostics

(TestSoftPowers). Modules were defined from the topological overlap matrix (TOM) and summarized by eigengenes (ModuleEigengenes with npcs=5). Intra-module connectivity (kME) was computed to identify hubs. Supervised UMAP embeddings of module hubs were generated (RunModuleUMAP with n_neighbors=5, min_dist=0.1, spread=2, target_weight=0.05) for geometric inspection. Module-trait correlations used Pearson correlation between module eigengenes and binary indicators for Responder, Intermediate and Non-Responder; multiple testing was controlled by Benjamini–Hochberg across the module-trait matrix.

##### Functional annotation, weighted module scoring and spatial projection

Functional enrichment for selected modules used clusterProfiler::compareCluster against Gene Ontology Biological Process (keyType=“SYMBOL”, org.Hs.eg.db), with term redundancy reduced via pairwise semantic similarity; dot plots and enrichment maps were rendered with enrichplot. Per-cell module scores were computed as kME-weighted mean expression of module genes, scaled by the fraction of expressed genes in the signature to penalize sparse activation; scores were written to Seurat metadata and visualized on UMAPs.

For spatial transcriptomics, SPATA2 objects were augmented with gene-set definitions (WGCNA modules and single-cell markers). Per-spot enrichment maps were generated using plotSurface with joint color/alpha scaling over histology; per-sample correlation matrices of module intensities summarized spatial co-activation. Program balance analyses contrasted aggregated responder-associated modules versus non-responder-associated modules using per-spot log2 ratios and per-sample summaries (median across spots).

#### Spatial transcriptomics analysis in MGM tissue

##### Visium CytAssist spatial transcriptomics protocol

In this study we performed spatially resolved transcriptomics from n=7 MGM patients (formalin-fixed, paraffin-embedded (FFPE) tissue blocks). The slide was dried at 37°C for 3min and placed inside the tissue slide cassette. Destaining was performed by adding 10 µl of 0.1N HCl to the tissue slide and incubating it on a thermal cycler with an adapter for 15min at 42°C. For FFPE tissue, this was followed by decrosslinking with 100µl of diluted decrosslinking buffer at 95°C for 60min and

22°C for 10min. The fresh frozen samples were moved to hybridization immediately after destaining. Human WT Probes v2 (2000657, 2000658) for spatial transcriptomics were diluted in Hybridization Buffer and incubated at 50°C for 18h. Following hybridization, the sections were washed three times at 50°C and then ligated at 37°C for 1h. After two washes at 57°C, the tissue slides were removed from the slide cassettes and stained with 10% eosin for 1min. After rinsing with 1X PBS, the slides were positioned into the Visium CytAssist, ensuring correct alignment. Probe Release Mix, prepared with Tissue Removal Enzyme, was added to each well of the Spatial Transcriptomics slide. The slides were then incubated at 37°C for 30min in the Visium CytAssist instrument. Following the run, the slides were washed with 2X SSC, and the Visium CytAssist Spatial Gene Expression slides were transferred to a new cassette for the next steps. Probe Extension Mix was added to the wells of the Visium Cassette, which was then placed on a thermal cycler at 45°C for 15min. After incubation, the Probe Extension Mix was removed, and 0.08M KOH was added for 10min to elute the probes. The collected probes were neutralized with Tris-HCl pH 7.0 before amplification with Pre-Amplification Mix and cleaned up using SPRIselect magnetic beads. After the run, the slides were washed with 2X SSC, and the Visium CytAssist Spatial Gene Expression slides were transferred to a new cassette for the next steps. Probe Extension Mix was added to well A1 and D1 of the Visium Cassette, which was then placed on a thermal cycler at 45°C for 15min. After incubation, the Probe Extension Mix was removed, and 0.08M KOH was added for 10min to elute the probes. These were collected and neutralized with Tris-HCl pH 7.0 before being amplified with Pre-Amplification Mix and cleaned up with SPRIselect magnetic beads. The probes were diluted 1:5 and loaded onto a qPCR cycler to determine the optimal amplification cycle number. Using the determined number, the probes were amplified and indexed using 2 distinct wells of Index Plate TS Set A. After a final SPRIselect cleanup, TapeStation was used to control successful library construction and calculate average base pair length.

#### Cell type deconvolution

To enable spatial deconvolution analysis, the SPATA object was converted into an AnnData structure compatible with the Python-based Scanpy toolkit. Deconvolution leveraged the GBMap single-cell atlas (>1 million cells) as a reference,[49] enabling assignment of spatial gene expression profiles to major brain and tumor cell types. To ensure consistency, gene names were aligned with those in the inf_aver data frame, which contains single-cell reference expression profiles, by filtering for shared genes. The AnnData object was then configured for Cell2location using the setup_anndata() function, specifying parameters such as the estimated number of cells per location and detection sensitivity. The Cell2location model was trained on a GPU for 500 iterations to optimize computational efficiency. Following training, the export_posterior() function was used to extract posterior distributions of cell type abundance, sampling 1,000 draws to estimate spatial proportions. The resulting median abundance estimates were stored in adata_vis.obsm["q05_cell_abundance_w_sf"]. These cell type abundance values were subsequently integrated back into the SPATA object using the addFeature() function from SPATA2, allowing for seamless continuation of downstream spatial analyses.

#### Spatial data analysis

Visium spatial transcriptomics data were processed in R using SPATA2 (v2.2). For more comprehensive analysis we merged our own samples (n=7) with n=35 published MGM.[50] For each sample, the corresponding SPATA2 object was imported. Orientation was preserved unless horizontal flipping was required for alignment (published data). Spot coordinates were retained in physical units (millimeters), and all spatial renderings were overlaid on the native histology image. Gene-set definitions were derived from two sources: WGCNA myeloid modules obtained from the single-cell network analysis, and marker sets identified by differential expression at the cell type level. For each module or marker class, a gene set table was constructed and appended to the SPATA2 object (@used_genesets). Enrichment scores for each gene set were calculated with joinWithGeneSets, yielding per-spot averages of expression across member genes, after SPATA2’s internal normalization. Spatial enrichment maps were visualized with plotSurface using joint color and alpha scaling. To quantify spatial program relationships across the cohort, spatial correlation matrices were computed across all gene sets and separately across WGCNA modules, producing heatmaps of spatial co-activation. To capture clinically relevant balance, modules were grouped into responder-associated (red, turquoise) and non-responder-associated (yellow, blue) aggregates. For each spot, a log2 ratio of responder to non-responder program scores was calculated, and per-sample summaries were taken as the median across spots. Complementary analyses computed per-sample mean scores for each aggregate, and samples were ordered by the difference to visualize gradients in program dominance.

#### Statistics and reproducibility

All tests were two-sided unless stated. Normality was not assumed for proportion data; therefore, non-parametric tests were preferred for differential abundance. Multiple hypothesis testing was controlled by Benjamini-Hochberg within each analysis family (DE, abundance, module–trait). Replicates are patient-level unless otherwise noted; cell-level analyses were restricted to within-sample comparisons or performed after subsetting to avoid pseudo-replication. No statistical method was used to pre-determine sample size for observational datasets; sample numbers match the scale of comparable single-cell studies. Randomization and blinding were not applicable to retrospective computational analyses. All software versions, key parameters and thresholds are stated above and in the accompanying scripts to ensure reproducibility.

#### Computational environment and reproducibility

Analyses were performed in R (4.3.2) and Python (3.11) orchestrated via reticulate (1.35). Core R packages were Seurat (5.0.3), SPATA2 (2.2), hdWGCNA (development snapshot, 2025-02), SingleCellExperiment (1.24), Matrix (1.6), ggplot2 (3.5.1), scattermore (1.2), clusterProfiler (4.10.0), DOSE (3.28), enrichplot (1.22), and org.Hs.eg.db (3.19). Python packages included scanpy (1.9.8), anndata (0.10.5), numpy (1.26), scipy (1.11), pandas (2.2), matplotlib (3.9), seaborn (0.13), and scVI-tools (1.4).

### Supplementary Figures

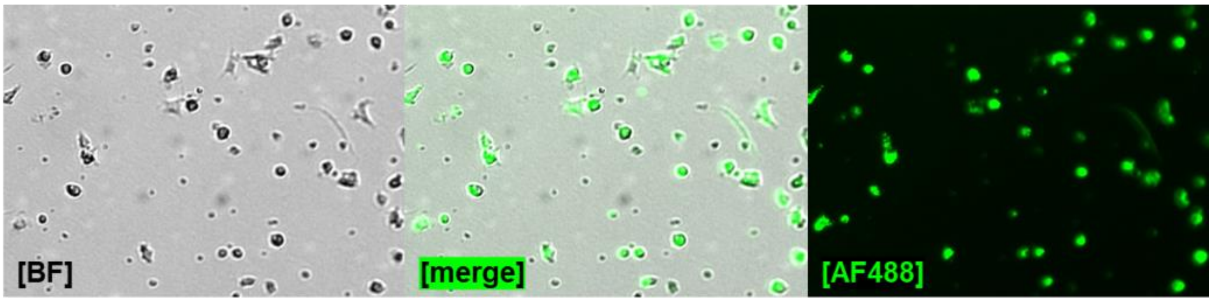


**Fig. S1: Purity control of tissue-derived CD11b+ macrophages in culture.**

Microscopic images of pure MGM-derived CD11b+ TAM culture as determined by uptake test of AF488-coupled acetylated low-density lipoprotein particles (acLDL) (brightfield, merged image, AF488 channel).

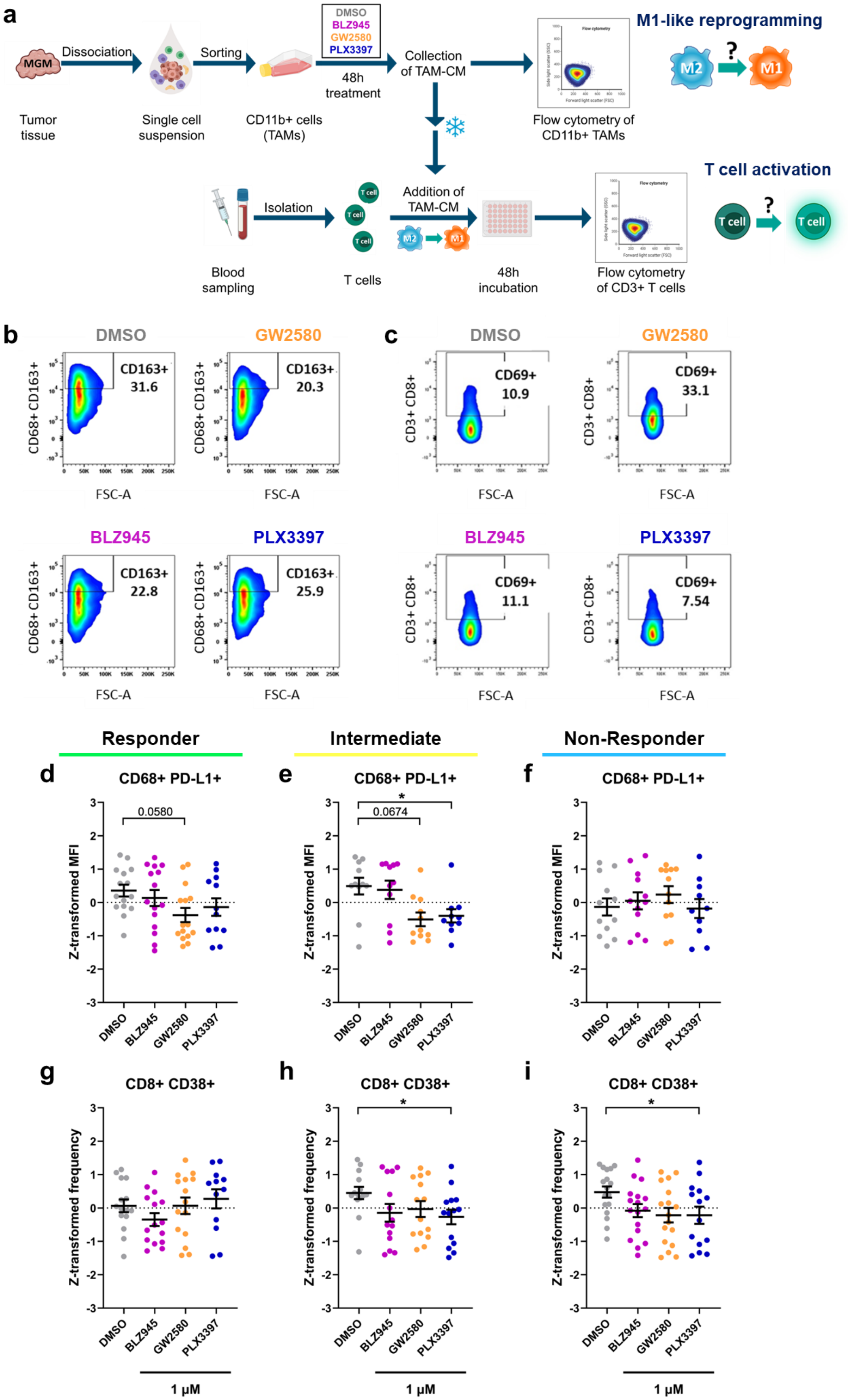

a
MGM
Dissociation
Sorting
DMSO
BLZ945
GW2580
PLX3397
48h treatment
Collection of TAM-CM
Tumor tissue
Single cell suspension
CD11b+ cells (TAMs)
Flow cytometry
Side light scatter (SSC)
Forward light scatter (FSC)
Flow cytometry of CD11b+ TAMs
M1-like reprogramming
M2
?
M1
Isolation
T cell
T cell
T cell
Addition of TAM-CM
M2
M1
Blood sampling
T cells
48h incubation
Flow cytometry
Side light scatter (SSC)
Forward light scatter (FSC)
Flow cytometry of CD3+ T cells
T cell activation
T cell
?
T cell
b
DMSO
CD68+ CD163+
CD163+ 31.6
FSC-A
GW2580
CD68+ CD163+
CD163+ 20.3
FSC-A
BLZ945
CD68+ CD163+
CD163+ 22.8
FSC-A
PLX3397
CD68+ CD163+
CD163+ 25.9
FSC-A
0 50K 100K 150K 200K 250K
c
DMSO
CD3+ CD8+
CD69+ 10.9
FSC-A
GW2580
CD3+ CD8+
CD69+ 33.1
FSC-A
BLZ945
CD3+ CD8+
CD69+ 11.1
FSC-A
PLX3397
CD3+ CD8+
CD69+ 7.54
FSC-A
Responder
Intermediate
Non-Responder
d
CD68+ PD-L1+
0.0580
Z-transformed MFI
3 2 1 0 -1 -2 -3
DMSO BLZ945 GW2580 PLX3397
e
CD68+ PD-L1+
*
0.0674
Z-transformed MFI
3 2 1 0 -1 -2 -3
DMSO BLZ945 GW2580 PLX3397
f
CD68+ PD-L1+
Z-transformed MFI
3 2 1 0 -1 -2 -3
DMSO BLZ945 GW2580 PLX3397
g
CD8+ CD38+
Z-transformed frequency
3 2 1 0 -1 -2 -3
DMSO BLZ945 GW2580 PLX3397
1 µM
h
CD8+ CD38+
*
Z-transformed frequency
3 2 1 0 -1 -2 -3
DMSO BLZ945 GW2580 PLX3397
1 µM
i
CD8+ CD38+
*
Z-transformed frequency
3 2 1 0 -1 -2 -3
DMSO BLZ945 GW2580 PLX3397
1 µM

**Fig. S2: CSF1R-targeting of patient-derived MGM-TAMs and their effect on peripheral T-cells.**

**(a)** Workflow for TAM isolation, treatment, analysis and treatment effects on T-cell activation. First, MGM-TAMs were isolated from patient-derived tumor single-cell suspensions, treated with SMIs BLZ945, GW2580 and PLX3397 at 1µM and characterized by flow cytometry. Secondly, blood-derived T-cells were incubated in the presence of TAM-conditioned media (TAM-CM) and analyzed by flow cytometry. **(b)** Flow cytometry plot illustrating CD163 expression of CD68+ TAMs in DMSO-treated and SMI-treated CD11b+ cells. Flow cytometry data according to stratified treatment subgroups showing **(d-f)** median fluorescence intensities (MFI) for PD-L1 for CD68+ MGM-TAMs and **(g-i)** frequencies of CD38-expressing CD8+ peripheral T-cells for **(d+g)** responder (n=16), **(e+h)** intermediate (n=14) and **(f+i)** non-responder (n=18) patients. The figures show Z-transformed data with the mean and SEM. Level of significance: *, $P<0.05$.

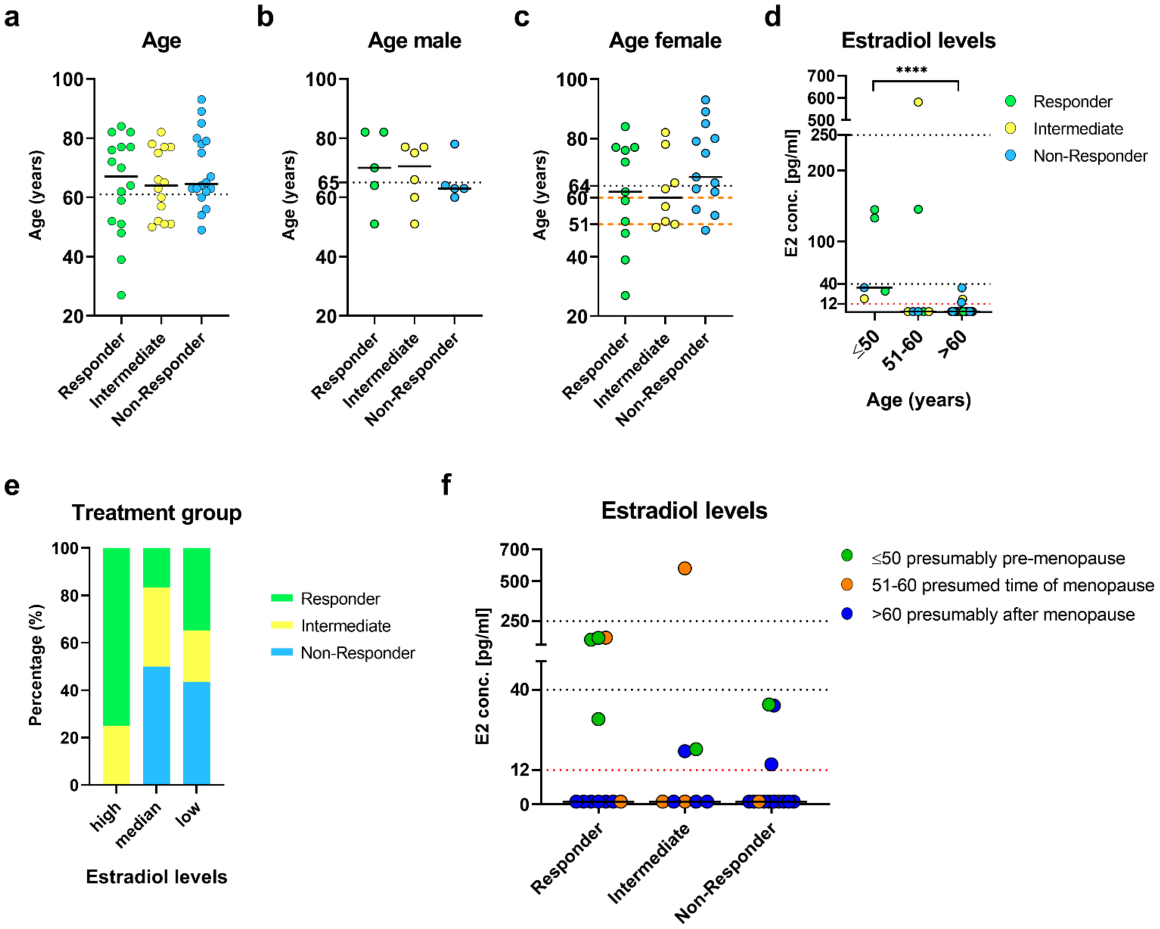


**Fig. S3: Age distribution among treatment subgroups in male and female patients and analysis of estradiol levels in serum of female patients.**

**(a-c)** Age of patients (median values drawn as dotted lines) in the **(a)** whole cohort, in **(b)** male and in **(c)** female patients (orange dotted lines indicate the presumed time of menopause). **(d)** Estradiol (E2) levels determined in blood-derived serum of female patients according to age groups (≤50y presumably before menopause, 51-60y presumed time of menopause, <60y presumably after menopause) with color code of treatment subgroups (responder, intermediate, non-responder). **(e)** Distribution of treatment subgroups according to estradiol levels (high, median, low). **(f)** Estradiol levels according to treatment subgroups with color code of age groups. Level of significance: ****, $P<0.0001$.

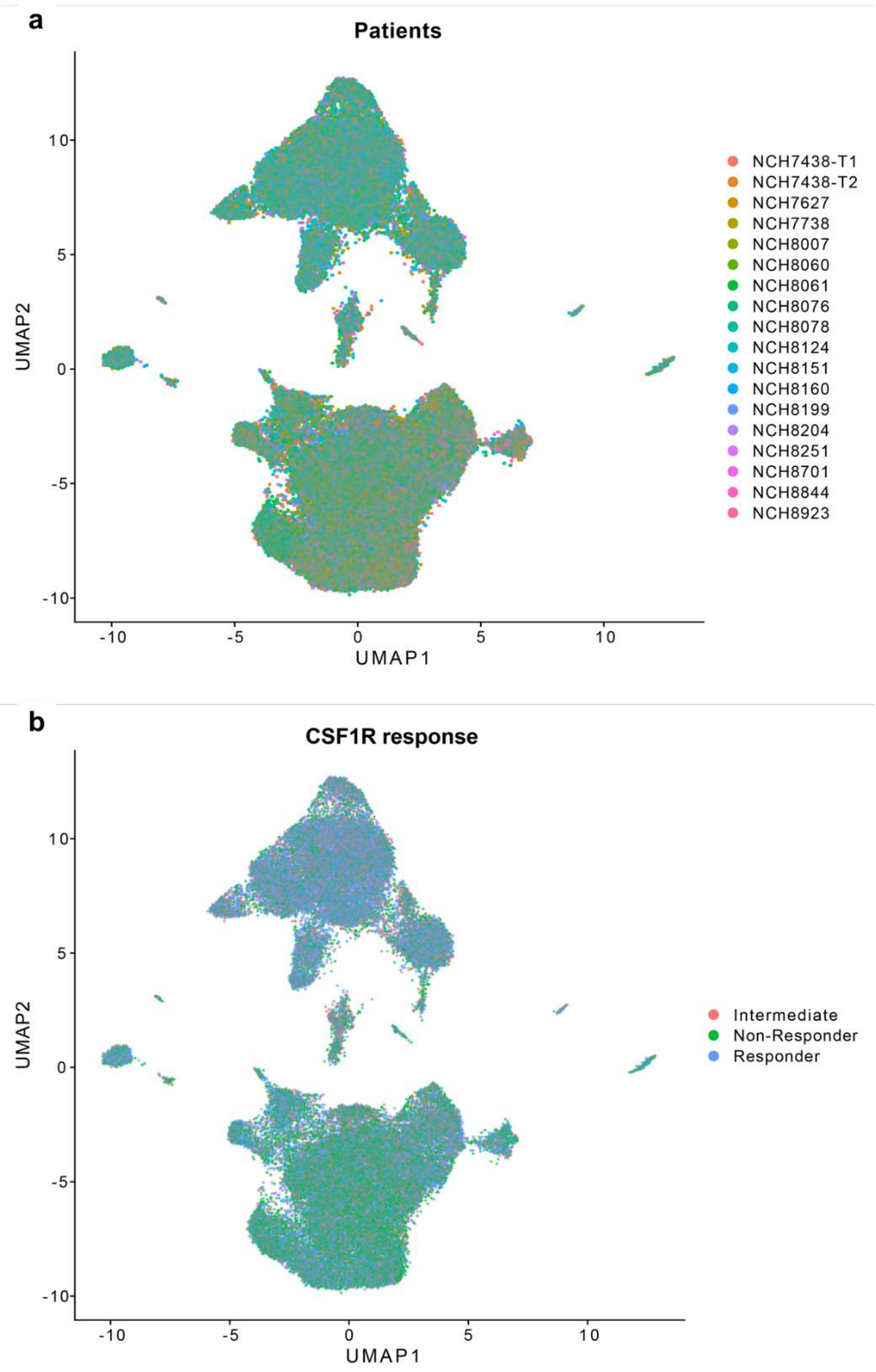



**Fig. S4: Single-cell RNA-sequencing analysis of MGM-derived immune cells.**

**(a)** UMAP representation of individual patients demonstrating sufficient horizontal data integration. **(b)** UMAP representation of individual patients according to the responder, intermediate or non-responder stratification.

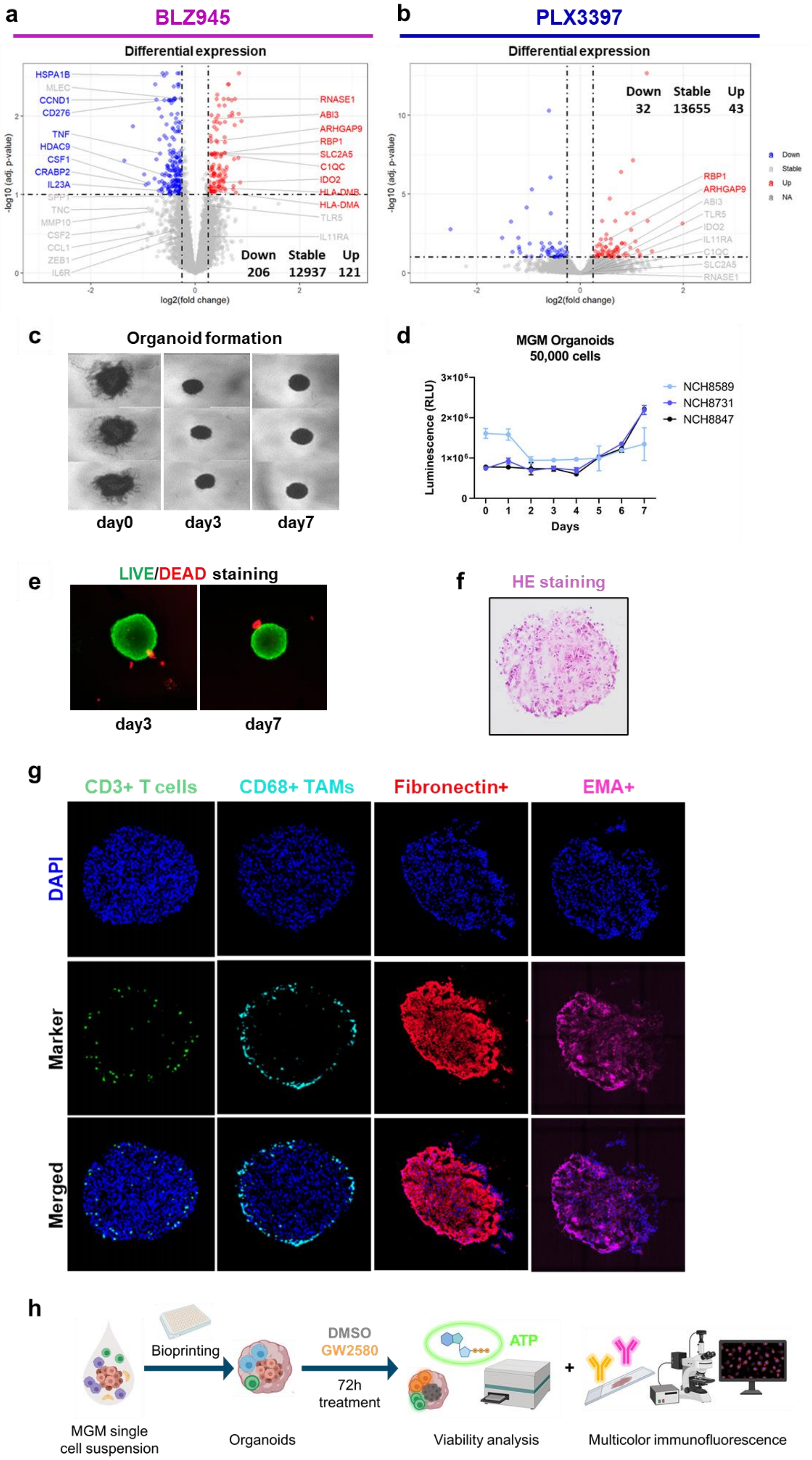

a
BLZ945
Differential expression
HSPA1B
MLEC
CCND1
CD276
TNF
HDAC9
CSF1
CRABP2
IL23A
SPP1
TNC
MMP10
CSF2
CCL1
ZEB1
IL6R
RNASE1
ABI3
ARHGAP9
RBP1
SLC2A5
C1QC
IDO2
HLA-DMB
HLA-DMA
TLR5
IL11RA
Down Stable Up
206 12937 121
-log10 (adj. p-value)
2
1
0
-2 0 2
log2(fold change)
b
PLX3397
Differential expression
Down Stable Up
32 13655 43
RBP1
ARHGAP9
ABI3
TLR5
IDO2
IL11RA
C1QC
SLC2A5
RNASE1
-log10 (adj. p-value)
10
5
0
-2 0 2
log2(fold change)
a Down
a Stable
a Up
a NA
c
Organoid formation
day0
day3
day7
d
MGM Organoids
50,000 cells
Luminescence (RLU)
$3×10^6$
$2×10^6$
$1×10^6$
0
0 1 2 3 4 5 6 7
Days
NCH8589
NCH8731
NCH8847
e
LIVE/DEAD staining
day3
day7
f
HE staining
g
CD3+ T cells
CD68+ TAMs
Fibronectin+
EMA+
DAPI
Marker
Merged
h
MGM single cell suspension
Bioprinting
Organoids
DMSO
GW2580
72h treatment
ATP
Viability analysis
+
Multicolor immunofluorescence

**Fig. S5: RNA-sequencing analysis in SMI-treated MGM-TAMs and patient-derived 3D *ex vivo* meningioma organoid model.**

**(a-b)** Volcano plots of differentially expressed genes comparing SMI-treated and DMSO-treated MGM-TAMs (blue, downregulated genes; red, upregulated genes) for **(a)** BLZ945, and **(b)** PLX3397. **(c)** Organoid formation was monitored over time under the microscope. **(d)** Viability analysis of MGM tumor organoids over the course of 7days using CellTiter-Glo 3D viability assay (n=3). **(e)** LIVE/DEAD staining on day 3 and day 7 with viable cells labeled in green and dead cells in red. **(f)** HE staining of cryosectioned organoid composed of 50,000 cells. **(g)** Immunofluorescence stainings of cryosectioned MGM organoids for CD3+ T-cells, CD68+ macrophages, MGM tumor cells (EMA+) and extracellular matrix (Fibronectin+). **(h)** Workflow for GW2580 treatment of MGM organoids. Patient-derived tumor organoids were generated by bioprinting and treated with GW2580 at three different concentrations (1µM, 5µM, 10µM).

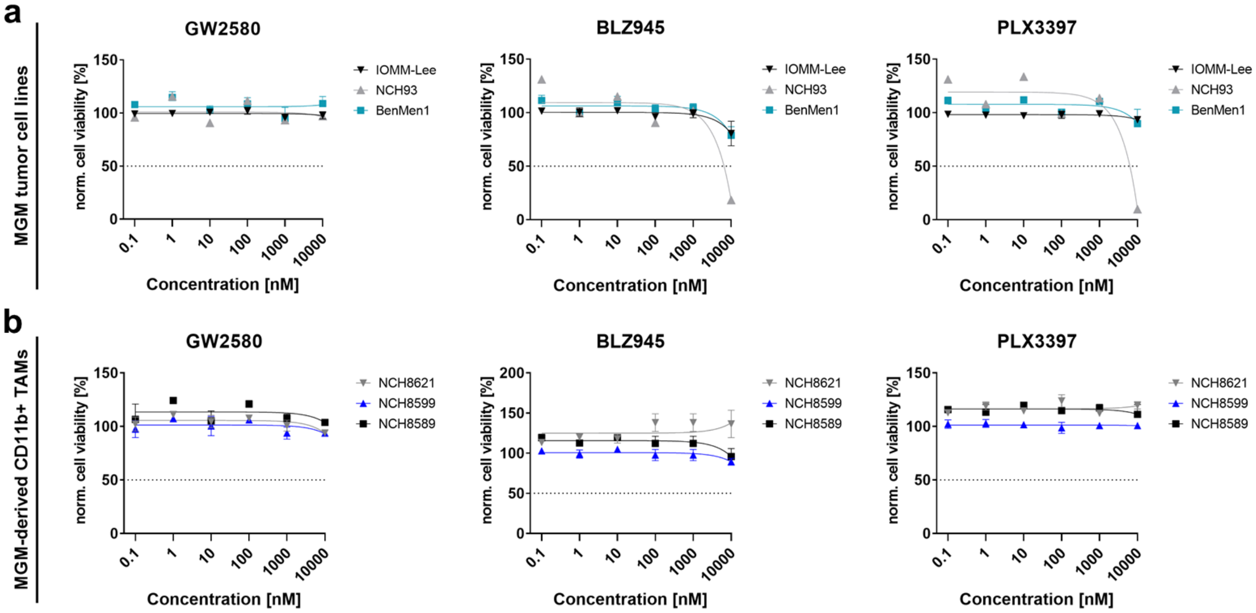


**Fig. S6: Control experiments of CSF1R-targeting in MGM tumor cell lines and MGM-derived TAM.**

**(a-b)** Control experiments to exclude direct cytotoxic effects of SMIs GW2580, BLZ945 and PLX3397 on **(a)** MGM tumor cell lines (n=3; Ben-Men-1, IOMM-Lee, NCH93) and **(b)** MGM-derived CD11b+ TAMs (n=3 patients) at higher concentrations normalized to respective control conditions (DMSO)

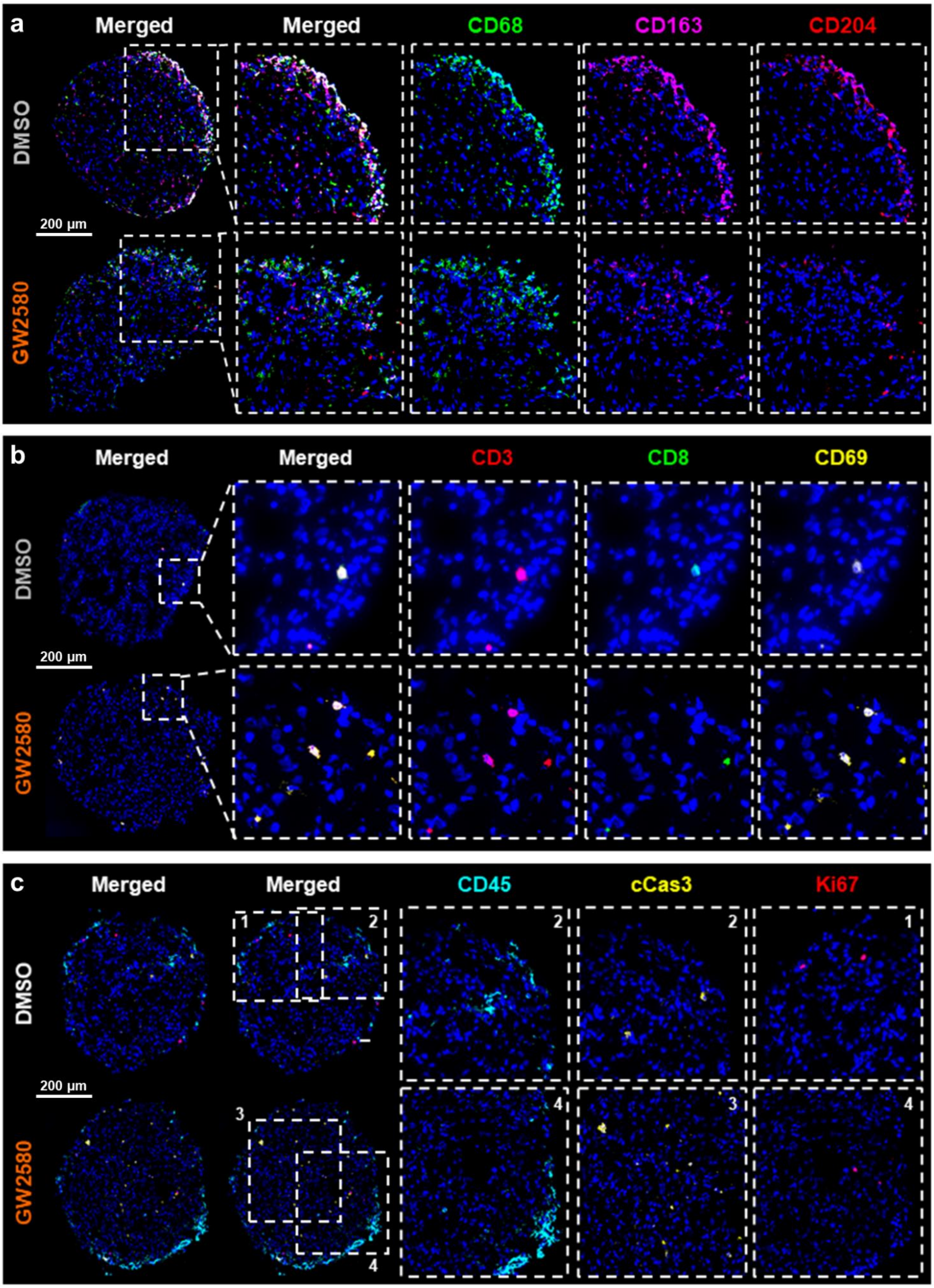

a
Merged
Merged
CD68
CD163
CD204
DMSO
200 µm
GW2580
b
Merged
Merged
CD3
CD8
CD69
DMSO
200 µm
GW2580
c
Merged
Merged
CD45
cCas3
Ki67
DMSO
1
2
2
2
1
200 µm
GW2580
3
4
4
3
4

**Fig. S7: Analysis of GW2580 treatment in MGM organoids by multicolor immunofluorescence staining.**

**(a-c)** Representative multicolor immunofluorescence images of DMSO- and GW2580(10µM)-treated and cryosectioned MGM organoids composed of 50,000 cells for **(a)** panel 1 (TAM staining) showing CD68+ (green), CD163+ (purple), CD204+ (red) cells or merged signal (white), **(b)** panel 2 (TIL staining) showing CD3+ (red), CD8+ (green), CD69+ (yellow) cells or merged signal (white), and **(c)** panel 3 showing CD45+ (turquoise), cCas3+ (yellow), Ki67+ (red) cells. Subsequent analysis was done using QuPath. White boxes mark zoom-in view of the representative organoid, and are numbered in (c) to distinguish zoomed-in areas. Scale bar is 200µm.

### Supplementary Tables

#### Table S1: Clinicopathological characteristics of meningioma patients.

| | | **Whole cohort (n=48)** | |
|---|---|---|---|
| **Variable** | ***n*** | **Patients (%)** | **Median (range)** |
| Sex | | | |
| Male | 16 | 33.33 | |
| Female | 32 | 66.67 | |
| Age | | | 64.5 (27-93) |
| WHO grade | | | |
| WHO°1 | 28 | 58.33 | |
| WHO°2 | 17 | 35.42 | |
| WHO°3 | 3 | 6.25 | |
| Event | | | |
| Primary | 33 | 68.75 | |
| Recurrent | 15 | 31.25 | |
| Subtype | | | |
| Transitional | 16 | 33.33 | |
| Fibrous | 3 | 6.25 | |
| Meningothelial | 4 | 8.33 | |
| Psammomatous | 1 | 2.08 | |
| Atypical | 17 | 35.42 | |
| Anaplastic | 3 | 6.25 | |
| NA | 4 | 8.33 | |
| Localization | | | |
| Convex | 28 | 58.33 | |
| Falxial | 9 | 18.75 | |
| Skull base | 4 | 8.33 | |
| Posterior cranial fossa | 4 | 8.33 | |
| Olfactorius | 1 | 2.08 | |
| Ventricular | 1 | 2.08 | |
| Spinal | 1 | 2.08 | |
| Resection grade | | | |
| Simpson 1 | 24 | 50.00 | |
| Simpson 2 | 14 | 29.12 | |
| Simpson 3 | 1 | 2.08 | |
| Simpson 4 | 9 | 18.75 | |
| Pre-operative radiotherapy | | | |
| Yes | 5 | 10.42 | |
| No | 43 | 89.58 | |
| Pre-operative glucocorticoids | | | |
| Yes | 9 | 18.75 | |
| No | 39 | 81.25 | |

Abbreviations: n, number; NA, not available; MGM, meningioma

**Table S2: List of media and buffers.**

| Solution | Composition | Company |
| --- | --- | --- |
| **BIT medium** | DMEM/Ham’s F-12 medium | ThermoFisherScientific |
| | 1% Glutamin | ThermoFisherScientific |
| | 1% penicillin/streptomycin | ThermoFisherScientific |
| | 20% BIT supplement | Pelobiotech |
| | 20ng/mL bFGF | Pelobiotech |
| | 20ng/mL EGF | Pelobiotech |
| **Fc blocking solution** | DPBS | Sigma-Aldrich |
| | IgG from human serum diluted 1:24 | Sigma-Aldrich |
| **Flow cytometry buffer** | DPBS | Sigma-Aldrich |
| | 5% EDTA | Genaxxon bioscience |
| | 0.5% AB-serum | Milan Analytica AG |
| **HM2% medium** | DMEM/Ham’s F-12 medium | ThermoFisherScientific |
| | 2% fetal calf serum (FCS) | Sigma-Aldrich |
| | 1.5% HEPES | ThermoFisherScientific |
| | 1% penicillin/streptomycin | ThermoFisherScientific |
| | 1% ITS-G supplement | ThermoFisherScientific |
| | 1% MEM non-essential amino acids | ThermoFisherScientific |
| | 1% MEM vitamin solution | ThermoFisherScientific |
| **T-cell medium** | X-Vivo 20 medium | Lonza |
| | 10% AB-serum | Milan Analytica AG |
| **Tumor cell medium** | DMEM medium | ThermoFisherScientific |
| | 10% FCS | Sigma-Aldrich |
| | 1% Glutamin | ThermoFisherScientific |
| | 1% penicillin/streptomycin | ThermoFisherScientific |

**Table S3: List of primary antibodies.**

| Assay | Target | Species | Conjugate | Company | Catalog number |
| --- | --- | --- | --- | --- | --- |
| TAM flow cytometry | CD68 | mouse | FITC | Caltag | #GM4152 |
| | HLA DR | mouse | Pe-Cy7 | BD Pharmingen | #560651 |
| | CD163 | mouse | PE | BioLegend | #333622 |
| | PD-L1 | mouse | PerCP-Cy5.5 | BioLegend | #329738 |
| T-cell flow cytometry | CD3 | mouse | AF700 | BioLegend | #317340 |
| | CD8 | mouse | FITC | BD Biosciences | #555634 |
| | CD4 | mouse | PerCP-Cy5.5 | BD Biosciences | #560650 |
| | CD69 | mouse | Pe-Cy7 | BD Pharmingen | #557745 |
| | CD38 | mouse | APC | BioLegend | #303510 |
| FACS | CD45 | mouse | AF647 | BioLegend | #304018 |
| | CD11b | mouse | BV421 | BioLegend | #101251 |
| Multicolor immunofluorescence stainings | CD68 | mouse | - | ThermoFisherScientific | #14-0688-82 |
| | CD163 | mouse | - | Bio-Rad | #MCA1853 |
| | CD204/MSR1 | rabbit | - | Sigma-Aldrich | #HPA000272 |
| | DC-LAMP | goat | - | R&D Systems | #AF4087 |
| | CD3 | mouse | - | BD Biosciences | #557851 |
| | NKp46 | goat | - | R&D Systems, | #AF1850 |
| | CD138 | goat | - | Novus Biologicals | #NB100-64980 |
| | CD8 | rat | - | Abcam | #ab60076 |
| | CD69 | mouse | AF647 | BioLegend | #310918 |
| | CD45 | mouse | AF647 | BioLegend | #304018 |
| | cCas3 | rabbit | - | Cell Signaling | #9661 |
| | Ki67 | mouse | - | BD Pharmingen | #550609 |
| | Fibronectin | rabbit | - | DAKO | #A0245 |
| | EMA/MUC1 | mouse | - | DAKO | #M0613 |

**Table S4: Marker genes for level 1 cell type annotation in single-cell RNA-sequencing analysis.**

| Level | Cell subset | Selected marker genes |
| --- | --- | --- |
| **Level 1** | B-cells | ***CD79A***, *CD79B, FCRL1, EBF1, TNFRSF13B, POU2AF1* |
| | CD4+ T-cells | ***CD3D***, ***CD3E***, ***CD3G***, *IL7R, LTB, RORA, PBX4, CRYBG1, IL32* |
| | CD8+ T-cells | ***CD8A***, ***CD8B,*** ***CD3D***, ***CD3E***, ***CD3G***, *GZMK, PBX4, CRYBG1, CCL5, IL32, NKG7, GZMH* |
| | Dendritic-cells | ***FLT3***, *EREG, FCER1A, CLEC10A, IL1R2* |
| | TAMs | ***NLRP3***, *DOCK4, IL1B, FMNL2, PLXDC2* |
| | Mast cells | ***CPA3***, *TPSAB1, TPSB2, MS4A2, GATA2* |
| | Microglia-like TAMs | ***P2RY12***, *ADGRB3, RBMS3, PLXDC2, LNCAROD* |
| | NK-cells | ***NKG7***, *CCL5, TMIGD2, KRT81, KRT86, TRDC, KLRF1, GNLY* |
| | NKT-cells | ***NKG7***, ***CD3D***, ***CD3E***, ***CD3G***, *CCL5, IL32, FGFBP2, GNLY, GZMB, GZMH* |
| | Proliferating cells | ***MKI67***, *BIRC5, RRM2, PCLAF, TYMS* |

**Table S5: Marker genes for level 2 cell type annotation in single-cell RNA-sequencing analysis.**

| Level | Cell subset | Selected marker genes |
| --- | --- | --- |
| **Level 2** | Naïve B-cells | - |
| | Activated B-cells | ***MS4A1***, *TNFRSF13B, TNFRSF13C* |
| | Plasma-cells | ***CD38*** |
| | Conventional DCs | ***CLEC10A***, *FLT3, HLA-DPB1, HLA-DQB1, HLA-DRA* |
| | Plasmacytoid DCs | ***S100A8, S100A9*** |
| | NK-cells | ***XCL2***, *KLRD1, CTSW, CD7, PRF1* |
| | NK-cells | ***KLRF1***, *GZMB, CD7, KLRD1, PRF1, SPON2, GNLY* |
| | NKT-cells | *SPON2, KLRD1, PRF1* |
| | CD8+ effector T-cells | ***GZMA***, *CD96, GZMH, GZMK, GZMM, HCST* |
| | CD8+ activated T-cells | ***CD69***, *HOPX, IFNG, JUNB* |
| | CD8+ cytolytic T-cells | ***CTSW***, *CD69, CD96, HCST, LCP1, KLRK1* |
| | CD8+ stress-associated T-cells | ***HSP8***, *HSP90AA1, HSP90AB1, HSPD1, HSPE1, HSPH1* |
| | CD8+ exhausted T-cells | ***LAG3***, *CD27, ICOS, TIGIT, VCAM1, TOX* |
| | CD8+ repressed T-cells | ***RASA3***, *SKAP1, TGFB1, TOX* |
| | CD8+ memory T-cells | ***SAMD3***, *INPP4B, THEMIS, SKAP1* |
| | CD4+ memory T-cells | ***INPP4B***, *IL7R, CD44* |
| | CD4+ regulatory T-cells | ***CTLA4***, *TIGIT, ICOS, CREM, CD28* |

| | | |
|---|---|---|
| **Level 2** | CD4+ effector T-cells | ***GZMK***, *GZMA, GZMM* |
| | CD4+ naïve T-cells | ***IL7R***, *CD52, CD48* |
| | Proliferating T-cells | *CD3D, LCK* |
| | Proliferating monocytes | *CDK1, TOP2A* |
| | Proliferating macrophages | *TOP2A* |
| | Classical TAMs | ***EGR1***, *CCL3, CCL3L1, IL1B, PLAUR* |
| | Microglia-like TAMs | ***P2RY12***, *MEF2A, MEF2C, HDAC9, CSF1R* |
| | Antigen-presenting TAMs | ***CD83***, *CCL3, CD74, CEBPD,* HLA class II genes, *C1QC, CCL3L1, C1QB, C1QA, IL1B, CSF1R, CSF2RA* |
| | Stress-associated TAMs | ***FTL***, *C1QA, C1QB, APOE, C1QC, CD74, RNASE1,* mitochondrial genes, HLA class II genes, *CSF1R* |
| | Tissue-resident TAMs | ***LYVE***, *FOLR2, MRC1, RNASE1, MERTK, F13A1, CD163, CSF1R* |
| | Angiogenic TAMs | ***SPP1***, *VEGFA, HIF1A, SOD2, CTSB, IL1B, PLAUR, CSF2RA* |
| | Fibrotic TAMs | ***PDGFB***, *OLR1, CCL3, CCL3L1, PLAUR, VEGFA, IL1B, DOCK4, CSF2RA* |
| | Regulatory TAMs | ***PPARD***, *MRC1, DOCK4, RNASE1, NFKB1, HIF1A, CD163, LGMN* |
| | Lipid-associated TAMs | ***AXL***, *LPCAT2, APOE, APOC1, C1QC, C1QB, C1QA, CSF2RA, CSF1R,* HLA class II genes |

**Table S6: Differentially expressed genes of MGM-derived TAMs upon SMI treatment.**

Level of significance: $p_{adj}<0.1$ and $Log_2(FC)>0.25$ for GW2580. Significant adjusted p-values are depicted in bold.

| | Gene | $Log_2FC$ GW2580 | Adjusted p-value GW2580 | $Log_2FC$ BLZ945 | Adjusted p-value BLZ945 | $Log_2FC$ PLX3397 | Adjusted p-value PLX3397 |
|---|---|---|---|---|---|---|---|
| **Down-regulated genes** | *MLEC* | -0.333268 | **0.000036** | -0.246710 | **0.006059** | -0.136670 | 0.393194 |
| | *HSPA1B* | -0.653193 | **0.000343** | -0.597871 | **0.003058** | -0.300933 | 0.402156 |
| | *IL23A* | -0.767163 | **0.002435** | -0.488905 | **0.091283** | -0.266640 | 0.687607 |
| | *CCND1* | -0.750632 | **0.003654** | -0.743229 | **0.006177** | -0.572034 | 0.162760 |
| | *CD276* | -0.510657 | **0.016435** | -0.593186 | **0.006259** | -0.285778 | 0.514910 |
| | *TNF* | -0.691302 | **0.016657** | -0.676271 | **0.029948** | -0.294970 | 0.691604 |
| | *SPP1* | -0.764582 | **0.034741** | -0.649440 | 0.104395 | -0.082051 | 0.965055 |
| | *TNC* | -1.181633 | **0.028583** | -0.899702 | 0.149938 | -0.221919 | 0.932212 |
| | *IL6R* | -0.258141 | **0.063679** | -0.164230 | 0.320122 | -0.209034 | 0.357466 |
| | *CSF1* | -0.902245 | **0.059637** | -0.898896 | **0.072078** | -0.504693 | 0.640532 |
| | *CRABP2* | -0.961701 | **0.059948** | -0.948336 | **0.074778** | -0.413662 | 0.762165 |
| | *CCL1* | -1.192916 | **0.091503** | -0.822334 | 0.310743 | -0.326577 | 0.904368 |
| | *CSF2* | -1.444607 | **0.099171** | -1.094138 | 0.259937 | -0.826259 | 0.676223 |
| | *MMP10* | -0.941558 | **0.091277** | -0.833427 | 0.163791 | -0.545091 | 0.664136 |
| | *ZEB1* | -0.558728 | **0.086077** | -0.395098 | 0.281809 | -0.245124 | 0.784816 |
| | *HDAC9* | -0.516221 | **0.095098** | -0.586185 | **0.056622** | -0.513313 | 0.263636 |
| **Up-regulated genes** | *SLC2A5* | 0.798475 | **0.000036** | 0.501462 | **0.030279** | 0.107439 | 0.909818 |
| | *ABI3* | 0.546307 | **0.000105** | 0.399755 | **0.010767** | 0.271567 | 0.292766 |
| | *RBP1* | 0.825003 | **0.000200** | 0.567453 | **0.029457** | 0.898609 | **0.000161** |
| | *ARHGAP9* | 0.432729 | **0.000200** | 0.305337 | **0.021158** | 0.369722 | **0.014811** |
| | *RNASE1* | 0.500213 | **0.010025** | 0.546518 | **0.006059** | 0.010590 | 0.990688 |
| | *HLA-DMB* | 0.631790 | **0.010969** | 0.490545 | **0.083002** | -0.114562 | 0.921902 |
| | *IDO2* | 0.663616 | **0.012385** | 0.542782 | **0.069797** | 0.385568 | 0.459242 |
| | *TLR5* | 0.416950 | **0.021332** | 0.310627 | 0.140047 | 0.178234 | 0.707921 |
| | *IL11RA* | 0.523671 | **0.035516** | 0.299636 | 0.343875 | 0.236594 | 0.722024 |
| | *HLA-DMA* | 0.345824 | **0.045906** | 0.314369 | **0.090385** | -0.047077 | 0.960634 |
| | *C1QC* | 0.367801 | **0.064273** | 0.429862 | **0.030279** | 0.135069 | 0.831495 |

**Table S7: Differentially expressed gene sets among GW2580-treated and DMSO-treated MGM-derived CD11b+ cells.**

Level of significance: $p_{adj}<0.1$ and $Log_2(FC)>0.25$. Significant adjusted p-values are depicted in bold.

| | Gene set ID | NES | Adjusted p-value |
|---|---|---|---|
| **Down-regulated gene sets** | HALLMARK_EPITHELIAL_MESENCHYMAL_TRANSITION | -2.623033 | **1.05E-08** |
| | GOBP_NEGATIVE_REGULATION_OF_TRANSFORMING_GROWTH_FACTOR_BETA_RECEPTOR_SIGNALING_PATHWAY | -2.306929 | **0.001053** |
| | REACTOME_EXTRACELLULAR_MATRIX_ORGANIZATION | -2.288712 | **0.000177** |
| | REACTOME_INTERLEUKIN_10_SIGNALING | -2.213664 | **0.004702** |
| | GOBP_MAPK_CASCADE | -2.002823 | **5.42E-05** |
| | REACTOME_COLLAGEN_FORMATION | -1.993499 | **0.030904** |
| | GOBP_ERK1_AND_ERK2_CASCADE | -1.830294 | **0.007415** |
| | HALLMARK_IL6_JAK_STAT3_SIGNALING | -1.698372 | **0.041335** |
| **Up-regulated gene sets** | REACTOME_INNATE_IMMUNE_SYSTEM | 1.483157 | **0.014356** |
| | REACTOME_INTERFERON_GAMMA_SIGNALING | 1.776418 | 0.113780 |
| | GOBP_PEPTIDE_ANTIGEN_ASSEMBLY_WITH_MHC_PROTEIN_COMPLEX | 1.988288 | **0.034511** |
| | GOBP_ANTIGEN_PROCESSING_AND_PRESENTATION_OF_PEPTIDE_OR_POLYSACCHARIDE_ANTIGEN_VIA_MHC_CLASS_II | 2.220659 | **0.004768** |
| | GOCC_MHC_CLASS_II_PROTEIN_COMPLEX | 2.288438 | **0.002604** |
| | REACTOME_IMMUNOREGULATORY_INTERACTIONS_BETWEEN_A_LYMPHOID_AND_A_NON_LYMPHOID_CELL | 2.306158 | **0.002698** |
| | GOCC_MHC_PROTEIN_COMPLEX | 2.378283 | **0.000888** |
| | REACTOME_COMPLEMENT_CASCADE | 2.407737 | **0.003190** |

*Abbreviations: GOBP, gene ontology biological process; GOCC, gene ontology cellular component; NES, normalized enrichment score.*
